# Coexistence of aerobic and anaerobic metabolism in a facultative marine denitrifier

**DOI:** 10.64898/2026.12.20.775675

**Authors:** Yamini Jangir, Emily J. Zakem, Daniel R. Utter, Yongzhao Guo, Britt Abrahamson, Francisco Martinez-Hernandez, Magdalena San Roman, Mary Ann Moran, Victoria J. Orphan

**Author notes:** Yamini Jangir, Indian Institute of Technology, Kanpur, Uttar Pradesh, India.

## Abstract

In anoxic aquatic environments, microorganisms oxidize organic carbon using alternative electron acceptors such as nitrate, fueling bioavailable nitrogen loss. Though models often employ a strict switch from aerobic to anaerobic respiration, theory and evidence suggest that aerobic and anaerobic metabolisms both persist in apparent anoxia when oxygen supply is low relative to electron donor availability. However, the physiological basis and ecological niche of such metabolic coexistence remain unresolved. Here, we used resource ratio theory to guide experiments and test predictions that the relative supply of oxygen and organic carbon regulates aerobic-anaerobic coexistence within a single population by examining the metabolic partitioning of a facultative denitrifier, *Marinobacter salexigens* str. D2M19. Chemical data and quantitative transcriptomics from continuous culture under varying supply rates of oxygen and carbon indicated that the population follows the theoretical predictions to first order, but in departure from theory, nitrite production and denitrification gene expression also indicated aerobic-anaerobic co-existence in oxic conditions. Single cell resolved sequential fluorescence in situ hybridization (seqFISH) indicated expression of denitrification genes in oxygen supplied systems as well as under anoxic conditions, consistent with the population-level pattern and suggested the possibility of metabolically specialized subpopulations in anoxic conditions. Results support the applicability of resource ratio theory, developed to understand competitive outcomes among distinct populations, to the metabolic partitioning within one facultative population. Collectively, results suggest that cells among the population are poised to respire aerobically or anaerobically across a wide range of conditions, which may provide ecological and biogeochemical resilience in a changing environment.

**Graphical abstract:** Experimental design to investigate co-respiration in batch-growth (top) and steady-state continuous (chemostat) growth (bottom). (Top) Marine broth (MB) 2216 agar plates were used to initiate seed cultures, which were transferred into liquid precultures (MB2216 and defined MBL minimal medium under oxic conditions) and subsequently inoculated into replicate batch flasks under three environmental conditions: oxic (O_2_), oxic with nitrate supplementation (NO_3_^-^ + O_2_), and strictly anoxic with nitrate supplementation (NO_3_^-^ only). (Bottom) Continuous cultures (bioreactor replicates R1 and R2) were initiated from precultures grown in defined MBL minimal medium under oxic with nitrate supplementation (NO_3_^-^ + O_2_), and driven to defined steady states by regulating gas and continuous substrate feeding (0.3 day^-1^) Continuous operation enabled assessment of the temporal stability of dual electron-acceptor utilization within a facultative population. Samples from both batch and continuous phases were collected for optical density, bulk geochemical analysis, flow cytometry, and transcriptomics. Samples from batch phase were harvested for optical density, geochemical analysis, and single-cell imaging (including mRNA-FISH). Samples for flow cytometry to evaluate single-cell complexity and granularity were harvested from continuous phase. This design enables systematic interrogation of stable oxygen and nitrate co-respiration. *Created with BioRender.com*.

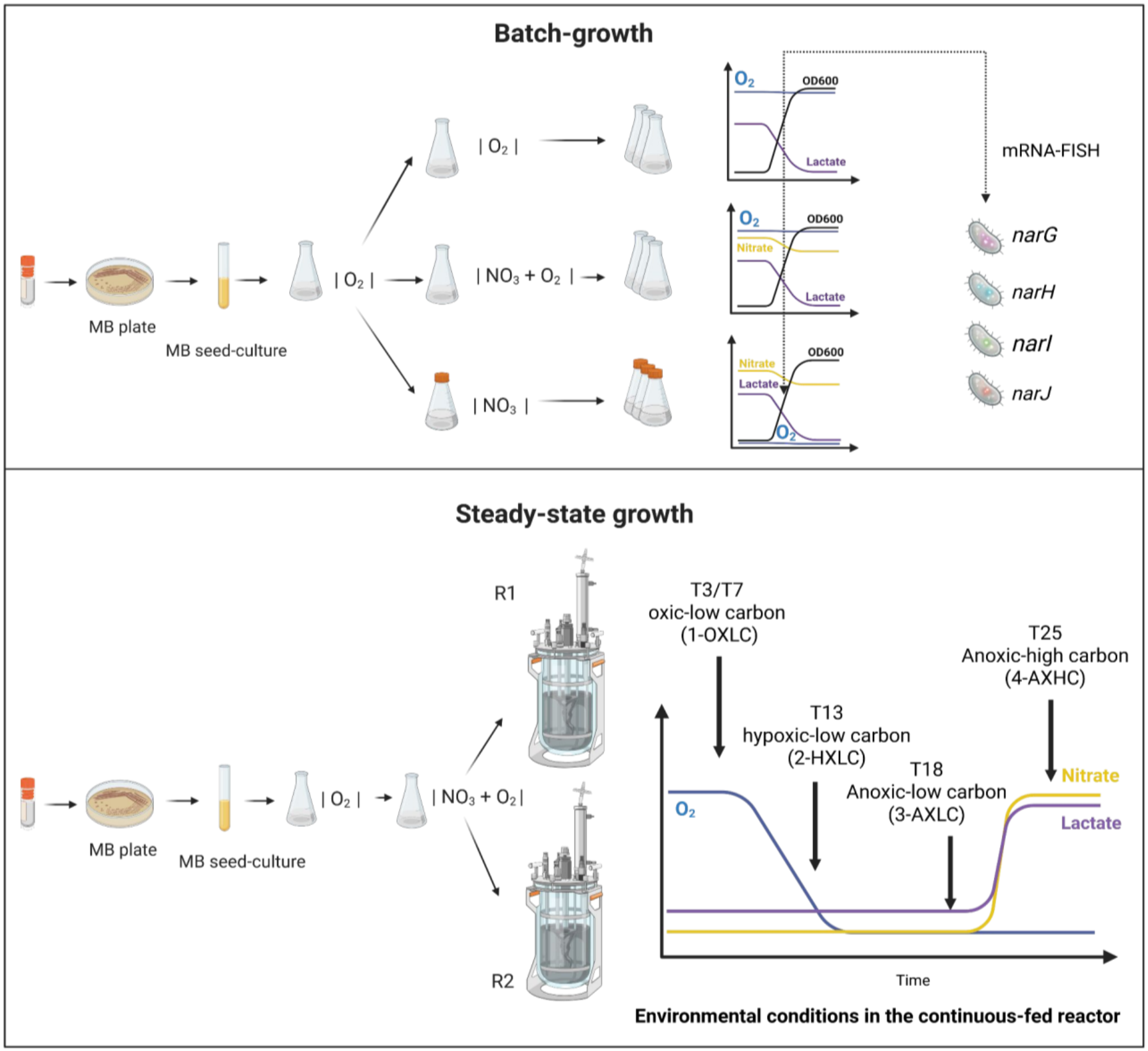

## Introduction

The respiration of organic carbon is central to global biogeochemical cycling [1–3] and Earth’s climate regulation [4, 5]. Although oxygen constitutes about 21% of Earth’s atmosphere and typically reaches up to 8 mg/L (ca. 250 µM) in surface waters, diffusion limitations and localized organic matter degradation create steep oxygen gradients in marine oxygen minimum zones, sediments, stratified lakes, wetlands, microbial mats, organic particles, and animal guts, fostering close spatial co-occurrence of aerobic and anaerobic processes [6]. These gradients underpin complex microbial networks, consisting of functionally active aerobic and anaerobic metabolisms, enabling microbes to maximize energy yields and sustain biogeochemical cycling under dynamically changing conditions.

In marine oxygen minimum zones (OMZs), such as within the Eastern Tropical North Pacific (ETNP) [7, 8], Eastern Tropical South Pacific (ETSP) [9, 10], Arabian Sea [11], and Bay of Bengal [12], dissolved oxygen concentrations decline to nanomolar levels or lower [13], creating vast mid-water ocean habitats that are nearly devoid of multicellular life [14], but full of metabolically diverse microorganisms. In many open-ocean OMZ environments, organic carbon is oxidized via denitrification, the stepwise reduction of nitrate to dinitrogen gas (N_2_) with intermediates nitrite (NO_2_), nitric oxide (NO), and greenhouse gas nitrous oxide (N_2_O). Denitrification is a primary pathway for the removal of bioavailable nitrogen from the ocean, with anaerobic oxidation of ammonium (anammox) also substantially contributing [15]. Metagenome-assembled genome (MAG) analyses from OMZ regions have revealed diverse denitrifying microbial populations and the modularity of the denitrification pathway, where populations having the genetic capability to catalyzing only a part of the denitrification pathway are more abundant than those with the capability to complete the full pathway, with the modularity likely governed by ecological dynamics [16, 17]. The majority of denitrifiers are likely facultatively anaerobic, with the capability to use either oxygen or nitrate as electron acceptors, in accordance with many laboratory and environmental studies [18–21].

In addition to anaerobic metabolisms, previous work has also reported the occurrence of “cryptic” oxygen cycling within ostensibly anoxic waters, where oxygen is both supplied and consumed *in situ* without measurable accumulation [22], indicating that aerobic respiration can be sustained under apparent anoxia. Indeed, aerobic growth has been theoretically predicted and experimentally demonstrated at nanomolar oxygen concentrations [23–25]. This observed metabolic co-existence of aerobic and anaerobic respiration challenges many biogeochemical models that aim to quantify and project global-scale nitrogen loss. Models that employ a strict switch from aerobic to anaerobic metabolism according to a critical oxygen concentration cannot capture the metabolic co-existence, potentially overestimating nitrogen loss. In contrast, ecological modeling approaches that resolve dynamic microbial populations can capture cryptic oxygen cycling, quantify the aerobic-anaerobic partitioning, and also resolve the biomass associated with each metabolism, which is useful for comparisons with molecular sequencing datasets [26, 27].

In conjunction with such ecological modeling, resource ratio theory predicts that aerobic and anaerobic respiration of organic carbon can coexist at equilibrium in anoxic conditions, even within a single facultatively aerobic population [27]. In principle, the ratio of aerobic to anaerobic respiration within the population should scale with the ratio of oxygen to organic carbon supply rates. The theory provides a quantitative framework for the aerobic-anaerobic metabolic coexistence by defining a normalized resource ratio metric (*φ*): the oxygen-to-carbon supply ratio relative to the demand ratio for aerobic respiration. In this framework, when sufficient oxygen is supplied for aerobic respiration, *φ* > 1, and solely aerobic respiration is expected. Insufficient oxygen is supplied for aerobic respiration when *φ* < 1, in which case aerobic-anaerobic coexistence among the facultative population is expected. In other words, when oxygen availability is insufficient to completely oxidize the organic carbon pool, and alternative electron acceptors are accessible, aerobic and anaerobic respiratory pathways can in principle coexist within the population as long as oxygen remains the energetically favorable electron acceptor. However, even though the model adequately describes the equilibrium state, which is useful for understanding the large-scale biogeochemistry of OMZs in broad brush strokes [27], it remains unclear how a facultative population changes its behavior over time. In OMZs, fine-scale ocean currents drive periodic oxygen intrusions that shape additional aspects of the biogeochemistry [28]. A critical step towards building a mathematical description of these transient population dynamics is to experimentally define the mechanisms by which facultatively aerobic populations use multiple electron acceptors and how this relates to their ecological strategies.

Thus, observations, theory, and modeling raise several fundamental questions about aerobic-anaerobic metabolic partitioning. Does a facultative population regulate its use of oxygen and nitrate in accordance with the ratio of oxygen to electron donor supply as theory predicts? How do changes in gene expression and population structure relate to metabolic partitioning in response to changing oxygen-to-carbon supply ratios? Additionally, how does aerobic-anaerobic coexistence manifest at the single-cell level? Specifically, do individual cells within a population metabolize both aerobically and anaerobically, or do distinct subpopulations specialize in each metabolism? Addressing these questions is key to understanding how facultative microbes sustain energy metabolism and influence nitrogen fluxes in oxygen-deficient environments. However, detecting coexistence in complex natural environments is challenging due to strong spatial and compositional heterogeneity in organic substrates and the metabolic diversity of microbial communities.

To develop an experimental framework for testing the predictions from resource ratio theory and beginning to answer the single-cell-level questions, we conducted controlled chemostat experiments with a facultative marine denitrifying strain, *Marinobacter* str. D2M19. *Marinobacter* species are metabolically versatile and widely distributed in marine environments, with many described as “aerobic denitrifiers”, able to denitrify in the presence of oxygen [29–32]. Guided by resource ratio theory and modeling, we tested whether the ratio of oxygen to organic carbon supply relative to demand (the normalized ratio *φ*; [26]) governs the partitioning of aerobic and anaerobic respiration. Using continuous chemostat cultures, we systematically modulated oxygen and carbon supply and quantified corresponding shifts in respiratory fluxes, gene expression, and morphological heterogeneity.

## Materials and Methods

### *Marinobacter* str. D2M19 and growth conditions

All experiments were performed using the laboratory strain *Marinobacter* str. D2M19, obtained from the laboratory of Prof. Otto X. Cordero at the Massachusetts Institute of Technology (MIT) as part of the Simons Foundation PriME culture collection. This strain was originally isolated from a polymer-degrading microbial consortium enriched from natural coastal seawater collected at Canoe Beach, Nahant, Massachusetts, USA (42°25′11.5″ N, 70°54′26.0) [33, 34].

### Media composition

All batch and continuous culture experiments were carried out in a defined MBL minimal medium formulated to support the growth of *Marinobacter* str. D2M19 under both oxic and anoxic conditions. The medium consisted of 20 g L⁻¹ NaCl, 3 g L⁻¹ MgCl_2_·6H_2_O, 0.15 g L⁻¹ CaCl_2_·2H_2_O, and 0.5 g L⁻¹ KCl as minimal medium salts; 0.27 g L⁻¹ NH_4_Cl (5 mM) as the nitrogen source; 0.27 g L⁻¹ Na_2_HPO_4_·7H_2_O (1 mM) as the phosphorus source; and 0.14 g L⁻¹ Na_2_SO_4_ (1 mM) as the sulfur source. The medium was buffered with 50 mM HEPES adjusted to pH 8.2. Each component was prepared as an individual stock solution and sterilized by autoclaving prior to assembly. Trace element and vitamin mixes were added from filter-sterilized stock solutions prepared following previously reported studies [35]. The final medium was supplemented with 10 mM sodium lactate (sterilized by autoclaving), serving as the sole carbon source and electron donor, and 40 mM sodium nitrate (sterilized by autoclaving) as the alternative terminal electron acceptor. The assembled medium was adjusted to a final pH of 8.2 and sterilized by filtration through 0.22 µm membranes to ensure sterility and prevent salt precipitation.

### Batch culture experiments

Frozen stocks of *Marinobacter* str. D2M19 was maintained in 20% (v/v) glycerol at -80°C. For each experiment, single colonies were obtained from freshly streaked MB2216 agar (BD Difco) plates and incubated overnight at 30°C. Individual colonies were inoculated into MB2216 broth and grown aerobically at 30°C with shaking to mid-exponential phase. Pre-cultures were then transferred into defined MBL minimal medium under different environmental conditions.

An initial batch experiment (n = 3, per environmental conditions) was conducted to assess whether D2M19 could grow via aerobic respiration, nitrate respiration, or fermentation (Supplementary Fig. 2). Cultures were supplied with 10 mM lactate as the sole carbon and electron donor and incubated under: (i) oxic conditions (“O_2_”), (ii) anoxic conditions with 40 mM nitrate (“NO_3_^-^”), and (iii) anoxic conditions without an external electron acceptor (fermentation control). Incubations were performed in 50 mL medium in 250 mL flasks at 30°C and 200 rpm. Samples were collected for optical density measurement (OD_600_) and analyte concentration (lactate, ammonia, and nitrate) measurements. Another batch experiment (n = 3, per environmental conditions) quantified respiratory responses with 10 mM lactate and under three different environment conditions: i) O_2_, ii) NO_3_^-^ + O_2_, and iii) NO_3_^-^ closed (Fig. 2). Cultures were incubated in 50 mL medium in 250 mL flasks at 30°C and 200 rpm. Growth was monitored by OD_600_ (after 5 min settling to minimize aggregation effects), and geochemical measurements included lactate, acetate, nitrate, sulfate, and dissolved oxygen. Dissolved oxygen was measured non-invasively using optode sensors (Neofox, Ocean Optics, USA). A third batch experiment (n = 3, per environmental conditions) evaluated the effect of oxygen transfer on nitrate reduction (Supplementary Fig. 3). Cultures were grown in 100 mL medium in 250 mL flasks at 0 or 200 rpm to alter oxygen availability. Initial lactate was increased to 25 mM, and geochemical measurements included lactate, nitrate, nitrite, and ammonium to resolve nitrogen transformation dynamics under oxygen-limited conditions.

### Chemostat continuous-flow stirred tank reactors operation

Continuous cultivation experiments were performed in two independent stirred-tank bioreactors (R1 and R2; double-jacketed glass bioreactors; Bioflow 115, New Brunswick, Eppendorf) with a working volume of 1.5 L to establish stable oxygen regimes and evaluate the response of *Marinobacter* str. D2M19 to varying oxygen and carbon availability.

The two chemostat reactors, R1 and R2, were operated using different oxygen-control configurations due to differences in gas delivery and hardware specifications. Both reactors functioned as continuous stirred-tank reactors (CSTRs) under identical temperature (30°C), pH (8.2 ± 0.05), and dilution rate of 0.33 day^-1^. They differed in impeller design, agitation speed, and dissolved oxygen (DO) regulation. R1 was equipped with a pitched-blade impeller and operated at 25 rpm, whereas R2 used a Rushton-type impeller and operated at 200 rpm. Despite the lower agitation speed in R1, visual inspection suggested similar bulk mixing between reactors.

Each reactor was inoculated with 75 mL of an exponentially growing *Marinobacter* D2M19 pre-culture (OD_600_ = 0.75) grown in MBL minimal medium containing 10 mM lactate with oxygen and nitrate (40 mM) supplied as electron acceptors in an open flask. Reactors were initially operated in batch mode under continuous aeration until biomass accumulation reached OD_600_ of 0.16 (R1) and 0.40 (R2), after which continuous flow was initiated at a dilution rate of 0.33 day^-1^ under oxic conditions. In this case, biomass stabilized at approximately OD_600_ = 0.045 (R1) and 0.060 (R2), corresponding to dissolved oxygen levels of approximately 95% (R1) and 85% (R2) air saturation. Dissolved oxygen was continuously monitored using an InPro 6830 dissolved oxygen sensor (Mettler Toledo).

Oxygen supply was subsequently reduced stepwise to establish different regimes. In R1, the reactor control loop was disabled, and oxygen availability was adjusted manually using independent rotameters connected to air and N_2_ gas tanks (settings 1-150 sccm; standard cubic cm min^-1^ range). Aeration was initially maintained using air alone (∼0.1 L min^-1^ air and 0 L min^-1^ N_2_), producing near-saturation oxygen conditions (95-98% DO) corresponding to regime 1 oxic-low carbon (1-OXLC) environment. Next, the rotameters were adjusted to 0.015-0.020 L min^-1^ air and 0.120-0.125 L min^-1^ N_2_ to establish intermediate ∼10% DO corresponding to regime 2 hypoxic-low carbon (2-HXLC). Finally, the rotameters were adjusted to 0.001-0.005 L min^-1^ air and 0.150 L min^-1^ N_2_ to establish low-oxygen/anoxic (∼0-1% DO) environments corresponding to regime 3 anoxic low carbon (3-AXLC) environments. In R2, the reactor was initially operated under oxygen-rich conditions using 100% air with 100 sccm (0.1 L min^-1^) air flow corresponding to regime 1 oxic-low carbon (1-OXLC) environment. Oxygen supply was then reduced stepwise by introducing N_2_ at 0.7 L min^-1^ and varying the mixed-gas composition. Intermediate oxygen conditions (∼10% DO) were established using a gas composition of approximately 74% air (0.1 L min-1) and 26% N_2_ (0.7 L min-1) corresponding to regime 2 hypoxic-low carbon (2-HXLC). Regime 3 anoxic low carbon (3-AXLC) environment (0% DO) was achieved by changing the gas composition to 46% air (0.1 L min^-1^) and 54% N2 (0.7 L min^-1^).

After establishing anoxic conditions during 3-AXLC regime, the carbon and nitrogen in the inflowing medium was then amended to 100 mM sodium lactate and 400 mM sodium nitrate in the stirred reactor conditions characterized by elevated carbon supply under oxygen limitation (defined as regime 4 anoxic high carbon, or 4-AXHC).

Throughout the chemostat experiments, following each environmental transition (oxygen or media change), D2M19 cultures were maintained for at least one complete reactor volume turnover before sampling to ensure steady-state conditions. Samples were collected aseptically at each steady state for cell counts (DAPI-stained microscopy), geochemical analyses, flow cytometry, and transcriptomics.

### Chemostat rate calculations

Consumption and production rates of dissolved carbon compounds, inorganic anions, and cations were measured throughout the experiment. Consumption rates are recorded as negative values and production rates are positive. Overall rates were calculated from the liquid phase mass balance:

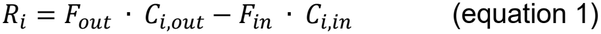

with R_i_ the molar rate (μmol·h-1), F the influent and effluent flow rates (L·h-1), and C_i_ the concentration of compound i (μmol·L). Effluent samples (C_out_) were collected directly from the bioreactor, while influent samples (C_in_) were collected using a three-way sampling port at inlet of the reactors. Flow rates were calibrated prior to reactor operation.

The maximum value of the oxygen uptake rate (OUR^max^; mmol·h^-1^) throughout the reactor experiment (equivalent to R_O2_^max^ using Eqn. 1) was calculated from the dissolved O_2_ balance, assuming OUR^max^ was equivalent to the oxygen gas-liquid mass transfer rate and the gas was in equilibrium dissolved O_2_ in the reactor, as:

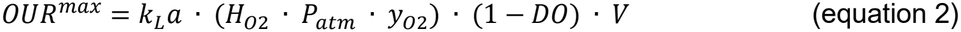

with k_L_a the estimated volumetric mass transfer coefficient (h^-1^), *H_O2_* the O_2_ Henry’s law coefficient (M/atm), P_atm_ the atmospheric pressure (atm), y_O2_ the inlet O_2_ gas fraction, DO the dissolved dissolved O_2_ measurement (DO), and V the average liquid volume. The outlet gas fraction was not measured, so it was assumed that the sparging rate was sufficiently high to ensure the inlet O_2_ gas fraction (y_O2,in_) was equivalent to the outlet O_2_ gas fraction (y_O2,out_). The van’t Reit correlation was used to estimate the volumetric mass transfer coefficient of the stirred tank reactors from the specific power input, superficial gas velocity, and reactor geometry assuming the media was a non-coalescing fluid [36]. All rate calculations were performed with a custom script in python version 3.11 [37] using the pandas, numpy, scipy, and sklearn packages.

### Calculation of normalized resource ratio ***ϕ***

The conditions allowing aerobic-anaerobic coexistence were estimated by calculating the previously derived normalized resource ratio *ϕ* [26]. Briefly, *ϕ* relates the relative supply rates of oxygen (O_2_) and carbon (C) to the oxygen demand of aerobic heterotrophy (*r*; mol O_2_ utilized per mol C utilized). When less O_2_ is supplied than required for more thermodynamically favorable aerobic heterotrophy, *ϕ* <1, and anaerobic heterotrophy can access the “excess” carbon supply coexist with aerobic heterotrophy. *ϕ* was calculated for every bioreactor timepoint as:

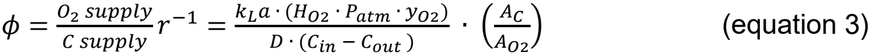

where “*C supply”* is the lactate supply rate, “*O_2_ supply”* is the calculated oxygen supply rate, *A*_C_ is the carbon demand of *Marinobacter* str. D2M19 (mol C), and *A*_O_ is the aerobic O_2_ demand of *Marinobacter* str. D2M19 (mol O_2_) per amount of growth, with *A*_C_ and *A*_O_ estimated from FBA (values in Table 2). The “*O_2_ supply”* is calculated similarly to OUR^max^ (Eqn. 2), but without the (1-DO) term, enabling us to use OUR^max^ to compare results against predictions from *ϕ*. Variables *k_L_a* and *y_O2_* were altered to control O_2_ supply across the chemostat regimes.

### Optical density measurements

*Marinobacter* str. D2M19 tends to form small cell aggregates during early growth, optical density measurements were standardized by allowing cultures to rest for 5 min to permit sedimentation of aggregates. The OD_600_ was then measured from the planktonic fraction using a spectrophotometer (Shimadzu UV-1800). A volume (∼0.5 mL) of this collected sample was fixed for cell counting using microscopy (see Methods: Sample collection for microscopy analysis and DAPI cell counts). This approach ensured consistent and reproducible quantification of planktonic growth across all batch and continuous conditions.

### Ion chromatography and extracellular metabolites sampling

Cellular biomass was removed from 2 mL culture aliquots by filtration through hydrophilic 0.22 µm polyethersulfone (PES) syringe filters (TISCH Scientific). The clarified filtrates were stored at -20°C until further analysis. For ion chromatography (IC), samples were diluted 1:50 in Type I ultrapure water and analyzed using ion chromatography on either a Dionex ICS-2000 (Supplementary Fig 2 and 3) or a Thermo Scientific Integrion HPIC (Fig 1, 2, and Supplementary Fig. 4) system. Anion (NO_3_^2-^, NO_2_^-^, SO_4_^2-^, C_3_H_5_O_3_^⁻^, C_2_H_3_O_2_^-^) and cation (NH_4_^3+^) separations were performed using AS19 and CS16 analytical columns, respectively. All IC analyses were conducted at the Water and Environment Laboratory, California Institute of Technology following previously established protocols [38–40]

**Figure 1:**
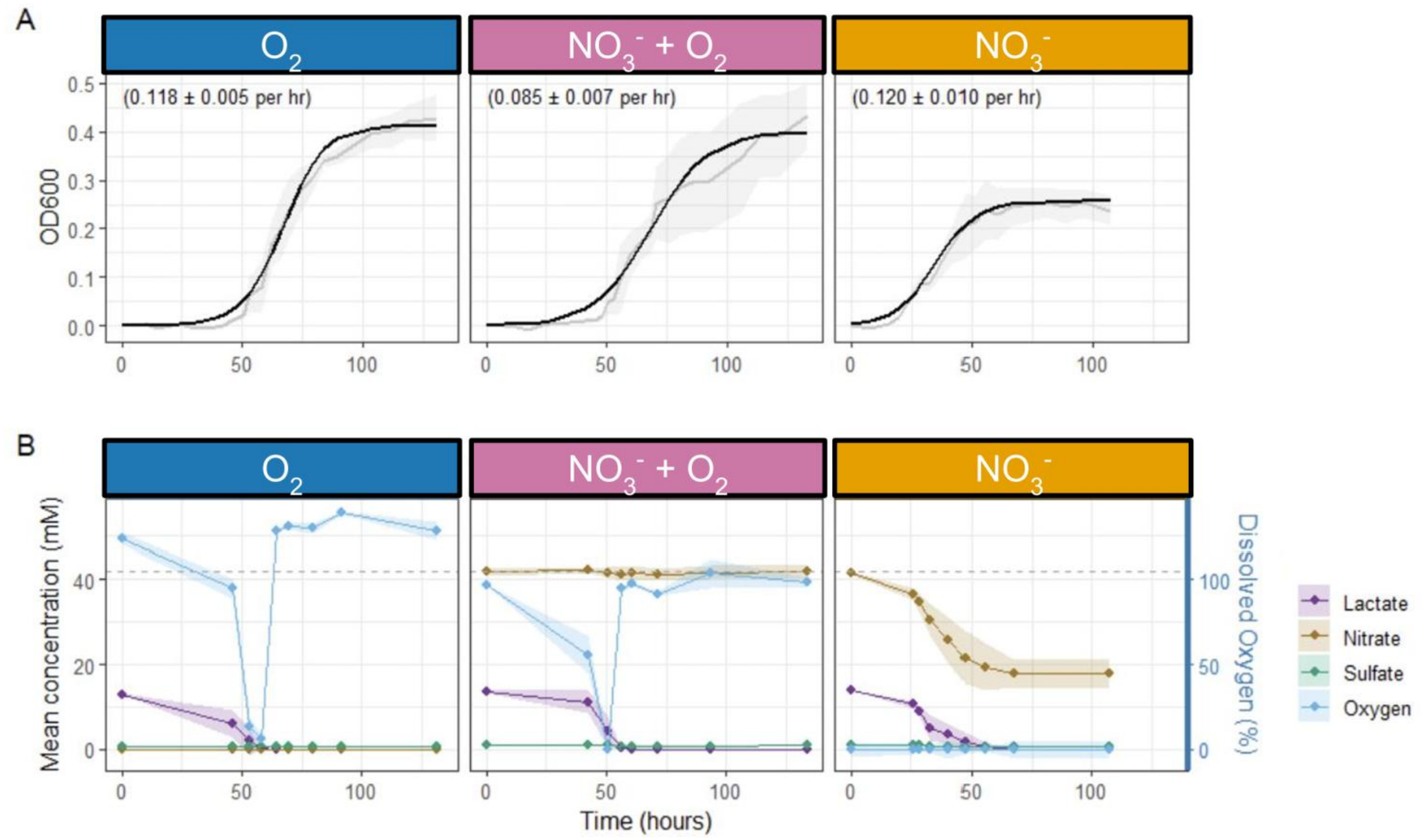
Demonstration of *Marinobacter* sp D2M19 as a facultative denitrifier. (A) OD_600_ and (B) geochemical profiles during growth of *Marinobacter* sp. D2M19 in defined MBL medium containing 10 mM lactate under three environmental conditions: (i) oxic (“O_2_”), (ii) oxic with nitrate supplementation (“NO_3_^-^ + O_2_”; 40 mM nitrate), and (iii) strictly anoxic with nitrate supplementation (“NO_3_^-^” closed). Comparable growth rates were observed under oxic and anoxic conditions (0.118 ± 0.005 h⁻¹ and 0.12 ± 0.01 h⁻¹, respectively), while co-availability of oxygen and nitrate reduced growth by approximately 25%. Lactate was fully consumed in all treatments with acetate accumulation limited to <0.1 mM. Nitrate reduction occurred primarily under anoxic conditions, with limited nitrate utilization when oxygen was present.

### Cell culture sampling for RNA extraction

Samples of D2M19 cells (2 × 3 mL) were collected into sterile, RNase- and DNase-free, non-pyrogenic microcentrifuge tubes. The samples were immediately centrifuged at 8,000 × g for 3 min (at room temperature; 22°C), and the supernatant was carefully discarded. The resulting cell pellets were flash-frozen in liquid nitrogen and stored at -80°C for RNA extraction.

### Primary seqFISH probe design

A custom-written Python program was used to design mRNA probes according to the previous study^53^. Briefly, 25-nucleotide (nt) sequences from each target gene were identified. Design parameters required probe sequences with GC content of 45-65%. The *in silico* identified candidate probe sequences were blasted against the target strain D2M19 genome to ensure specificity. Blast hits with a 15-nt match on any sequences other than the target gene were considered off targets and dropped. The primary probe oligos were then ordered from Integrated DNA Technologies.

### seqFISH readoutprobe design and synthesis

Readout probes of length 15-nt were randomly generated with combinations of A, T, G, or C nucleotides. Probe sequences with a GC-content of 40-60% were selected. To minimize cross-hybridization of the readout probes, any sequences with ten contiguous matches against the genome and against other readout probes were removed. The reverse complements of these probes were included in the primary probes according to the designed barcodes for seqFISH (Supplementary Datafor detailed sequences of the probes) [41]. The readout probes were conjugated to Alexa Fluor 647-NHS ester (*narI* and *narH*) or Cy3-NHS ester (*narJ* and *narG*) purchased directly from Integrated DNA Technologies.

### Coverslips treatment for seqFISH

Coverslips were functionalized by immersing 1M NaOH at 22°C for 1h, followed by 1M NaOH immersion for another 1h. After cleaning, the coverslips were treated with 100 µg/µL of poly-L-lysine in water for >1h at 22°C. The treated coverslips were then rinsed 3-times with water and air dried in a laminar flow hood and UV-sterilized.

### Sample collection for microscopy analysis

The protocol was modified from the seqFISH protocol[42]. Briefly, the collected samples were mixed 1:1 with freshly prepared 2% paraformaldehyde (PFA) in 3x phosphate-buffered saline (PBS) to achieve a final concentration of 1% PFA and incubated at room temperature (22°C) for 1h. Fixed samples were washed 3-times with 2X SSC (Saline-sodium citrate buffer). The cells were then resuspended in 1 mL of 70% EtOH: PBS solution and stored in -20°C for subsequent experiments.

### DAPI cell counts

For microscopy, samples were serially diluted 5–10-fold in 1× PBS. A 10 µL aliquot of each dilution was spotted onto individual wells of a 10-well glass slide and stained with DAPI using Citifluor AF1 non-hardening antifade mounting medium (Electron Microscopy Sciences, USA). The DAPI mounting medium was prepared by combining 50 µL of a 1 mg/mL DAPI working stock with 10 mL Citifluor AF1 and 1 mL filter-sterilized 1x PBS (pH 7.0–7.5), yielding a final DAPI concentration of 4.5 µg/mL. Multiple fields were imaged and counted for each sample. Cell concentrations were calculated based on the imaged area, sample volume, and dilution factor. Cell counts were then compared with the corresponding OD600 measurements (Supplementary Fig. 12); Although cell density generally increased with OD600, microscopy-derived cell concentrations deviated from a linear relation at OD600 > 0.5; giving rise to uncertainty in the per cell quantification. Therefore, for transcriptomic analyses, an approximate cellular abundance of ∼100 mRNA molecules/cell were assumed to provide a consistent basis for estimating transcript abundance at single cell level.

### Sample preparation for seqFISH analysis

Using a pipet, 2 µL of fixed cells were mounted onto functionalized coverslips. After drying at 22°C, the coverslips were sealed in a flow-cell chamber (Grace Bio-Labs), and pre-washed once with 30% formamide, 2X SSC (200 µL; 5 min each) twice, followed by 1xPBS wash (200 µL; 5 min each) twice. After washing, cells were permeabilized with 100 µL lysozyme (100 µg/mL in GTE buffer) for 5 min to facilitate probe penetration. The GTE buffer was prepared using 25 mM Tris-HCl (pH 8.0), 50 mM glucose, and 10 mM EDTA. Finally, cells were washed twice with 2× SSC (5 min each) and processed for FISH.

### Hybridization of primary probes for seqFISH

Primary probes targeting the 4 *nar* genes were added in the flow cell chamber at a final concentration of 100 nM in hybridization buffer (40% formamide, 2X SSC, 10% Dextran sulfate, 100µg/ml BSA). The hybridization proceeded for 12h in a humid chamber at 37°C. After hybridization, the samples were then washed with 40% formamide in 2X SSC, 0.1% SDS, 0.1% Triton at 37°C for 30 min to remove non-specific binding of the primary probes and removing potential background signal.

### seqFISH imaging

A Zeiss LSM 980 confocal was used for the serial rounds of FISH imaging of each coverslip mounted in the flowthrough chamber. Samples underwent sequential rounds of hybridization, washing, imaging of *narI* (Fluor 647–NHS ester), nar*J* (Cy3-NHS ester) transcripts, probe stripping, and washing, followed by a second round of hybridization, washing, and imaging of *narH* (Fluor 647–NHS ester) *and narG* (Cy3-NHS ester) transcripts. The serial hybridization buffer contained two unique sequences of the 15-nt readouts conjugated to either Alexa Fluor 647 (50 nM) or Cy3 (50 nM) (10% formamide, 2X SSC, 10% Dextran sulfate, 100µg/ml BSA). Each round of hybridization was incubated for 20 minutes at 22°C. After hybridization, the cells were washed with ∼300 μL of 10% formamide wash buffer (10% formamide and 0.1% Triton X-100 in 2X SSC) to remove excess readout probes and non-specific binding. Then, after immerging with DAPI solution (1xPBS) (for cell contour registration for later analysis), the sample was imaged. After imaging, the 15-nt readout probes were stripped off using a high formamide stripping buffer whereas the longer primary probes (30-nt) were retained due to stronger DNA-RNA hybridization [41]. The stripping buffer contained 55% formamide, 2X SSC, and 0.1% Triton X-100. On average, the 15-nt readout probes were removed after a 5 min incubation with the stripping buffer. The stripping buffer was then removed with 2X SSC. After stripping, the sample was ready for the next round of hybridization with readout probes for the next set of target genes.

DAPI images were used for segmentation using ilastik (v1.4.2) (‘pixel classification workflow’). Any touching cells after automated segmentation were corrected manually. The cellular geometry (circularity) was computed by regionprops (MATLAB_R2024b). An initial estimate of the drift between the DAPI image for each serial hybridization round was found using imregcorr and then corrected using imwarp (MATLAB_R2024b). Positively hybridized mRNA spots localized in each cell were performed using the method of Particle Localization and Tracking (radialcenter, TrackingGUI_rp.m, MATLAB_R2024b) [43], and those only localized within the segmented cell regions were considered as the positive signals. Spots that could not be assigned to any cell were excluded from the analysis. The variation between different genes labeled with the different fluorophores was not evaluated.

### FACS sampling and analysis

Samples (1 mL), from both the chemostat reactors at different regimes, were collected into sterile, RNase- and DNase-free microcentrifuge tubes and stored at 4°C until analysis (within 24 h of collection). Prior to flow cytometric analysis, samples were gently homogenized by pipette mixing to disperse small aggregates formed during growth. Cell suspensions were diluted 1:10 in sterile 1xPBS to achieve a target event rate of <1,000 events s^-1^ during acquisition. For enumeration and physiological profiling, cells were stained with SYBR Gold for nucleic acid quantification. Staining was carried out in the dark at room temperature for 15 min. Samples were then analyzed using a Cytoflex S Analyzer equipped with 488 nm excitation lasers. Forward scatter (FSC) and side scatter (SSC) were recorded to assess cell size and internal complexity/granularity, while green fluorescence (detected with a 530/30 nm band-pass filter) was used to measure SYBR™ Gold signal. Instrument calibration was performed and background noise and debris were excluded by gating on FSC and SSC thresholds determined from sterile medium controls. All samples were acquired with at least 10,000 events per replicate. Data acquisition was carried out using the Cytoflex S Analyzer software, and subsequent analyses were performed in FlowJo v10.

### RT-PCR

The bulk RNA from each experimental condition was extracted using Zymo Quick-DNA/RNA™ Microprep Plus Kit (D7005, Zymo Research). After removing DNA, the cleaned RNA was used for cDNA synthesis (First Strand cDNA Synthesis Kit, K1612, Thermo). Newly synthesized cDNA served as the templates for subsequent PCR. PCR primers for the four genes in str D2M19 are provided below. The PCR thermocycler program included an initial denaturation 94°C for 3 min, followed by 35 cycles of 94°C for 30 s, 60°C for 30 s and 72°C for 45 s. The PCR products were visualized via agarose gel (5 µL loaded of 25 µL total PCR volume) with 1 µL of 100 bp ladder (exACTGene DNA Ladders, BP2571100, Fisher).

*narI*: forward: TGTCTGGTTGGTGGTGCAAT; reverse: CTTCCGCCCGAAATACTCCA; (351 bp product)

*narJ*: forward: TGGAAATCGACGCCAAGGAA; reverse: TGGTCTGGGTTTGCTCCATC; (375 bp product)

*narH*: forward: TTGCCGAAGATCGAAAGCCT; reverse: TTCCTGCAGCTGTTTCGGAT; (444 bp product)

*narG*: forward: CGTATGTCCACCACTTGCCT; reverse: CGAGATAATCTTGCGGGGCT; (705 bp product)

### RNA extraction and transcriptome sequencing

The RNA extraction and sequencing was previously described[44, 45]. In brief, cell pellets were suspended in 150 µL TE (1X, pH 8.0) and two mRNA standards (MTST5 and MTST6) were added at an amount estimated to be ∼1% of expected total RNA. Lysozyme was added to reach 1 mg/mL and the samples were incubated at 37°C for 15 min. Two volumes of TRIzol reagent were added and RNA purified using the Direct-zol RNA Microprep kit (Zymo Research) according to manufacturer recommendations with on-column Dnase I digestion. Total RNA was then treated with TURBO DNase (AM2238; 0.1 volume TURBO DNase buffer and 1 µL TURBO DNase added and incubated at 37°C for 20 min) and cleaned using the RNA Clean & Concentrator-5 (Zymo Research). The total RNA was then sent to the University of Georgia Genomics and Bioinformatics Core (GGBC) for library prep with rRNA depletion and sequencing by NextSeq 2000 platform (SE50, Illumina, San Diego, CA, USA). The average number of reads per sample was 64975098 ± 5100525 (mean ± sd) (n = 16).

### Transcriptomic analysis

All parameters can be found in the reproducible workflow available at GitHub. Transcript abundance from short read was quantified against the GCA_018860765.1 ID genome using kallisto [46] using default parameters and 100 bootstraps. Counts were read into R v4.5.1[47] with tximport [48] and normalized and analyzed with DESeq2 using Wald tests [49]. The DESeq contrasts were split to compare Day 13 (2-MXLC) vs. Day 7 (1-OXLC, baseline) and Day 25 (4-AXHC) vs Day 18 (3-AXLC) to maximize the signal of diminishing oxygen (first contrast) and the effect of increasing carbon (second contrast).

Quantitative transcripts copy number was determined by multiplying the ng of each standard added per sample by the molecular weight, determining the total copies of each standard in each sample’s total RNA pool. For each sample, a conversion factor in units of copies/read was then determined by dividing this total copy number of each standard by the number of short read counts observed for this standard via kallisto abundance (i.e. TPM). All transcript abundances were converted to copies using each factor, and the mean was taken to account for inter-standard differences. Transcript copy numbers were then normalized to cell counts using an estimate of 5 femtograms of RNA per cell based on literature reports [44, 50–52], beacuse there was large uncertainty between cells/mL versus OD_600_ measurement, and the final per-cell normalized mRNA count totals matched the expected range of 100s of mRNAs per cell. For transcript rank abundance, all replicates were averaged by timepoint to calculate a mean transcript count, and the resultant count was then ranked.

Genes were annotated with NCBI COGs [53] and KEGG using anvi’o [54]

The number of cells in a homogenous population expected to have mRNA molecules at a given timepoint was extrapolated from the cell-normalized bulk transcriptome data via a negative binomial model in R (pnbinorm) as this distribution has been shown to approximate the distribution of mRNA molecules in individual bacterial cell[55]. We modeled the proportion of expected cells by calling the function as pnbinom(q = k, size=N, mu = copies, lower.tail = F), where *k* is the threshold for detection (i.e., 1 for the assumption seqFISH can detect 1 mRNA), *N* is the number of mRNAs expected per cell which we fixed at 500, and *copies* is the empirically derived number of per-cell-normalized mRNA copies from the quantitative bulk transcriptome.

### Metabolic budgets using Flux Balance Analysis

To support interpretation of the experimental data, we performed Flux Balance Analysis (FBA) to estimate cellular metabolic budgets, including relative substrate uptake, metabolite secretion, and biomass yield, using a semi-curated genome-scale metabolic model of *Marinobacter* str. D2M19. The draft reconstruction of the metabolic network was generated with CarveMe [56], employing the gap-filling option to ensure model viability under two experimentally validated growth conditions: (i) marine broth supplemented with lactate as the sole carbon source and oxygen as the terminal electron acceptor, and (ii) the same medium supplemented with nitrate as an alternative electron acceptor.

To improve representation of nitrogen metabolism, three reactions were manually added to the draft model: a nitrogen transport reaction, a nitrogen exchange reaction to permit nitrogen gas export, and a nitrite reductase reaction to enable conversion of nitrite (NO_2_^-^) to nitric oxide (NO). The final curated model comprised 1,032 genes, 2,074 reactions, 1,392 metabolites, and 202 exchange reactions.

FBA simulations were performed using the COBRA Toolbox v 0.25.0 [57] implemented in MATLAB, optimizing for cellular growth rate as the objective function. FBA calculates the steady-state distribution of reaction fluxes that maximizes biomass production while satisfying stoichiometric and environmental constraints. The simulated growth medium was conFig.d to approximate the experimental MBL minimal medium, containing Ca²⁺, Cl⁻, Co²⁺, Cu²⁺, Fe²⁺/Fe³⁺, K⁺, Mg²⁺, Mn²⁺, MoO₄²⁻, Na⁺, NH₄⁺, NO₃⁻, Ni²⁺, PO₄³⁻, SO₄²⁻, Zn²⁺, and trace cofactors including riboflavin, biotin, thiamine, ascorbic acid, pantothenate, folate, nicotinate, 4-aminobenzoic acid, pyridoxine, lipoic acid, NAD, thiamine pyrophosphate, and cyanocobalamin. Lactate was provided as the sole carbon and energy source. For simulations of aerobic respiration, molecular oxygen was included as the terminal electron acceptor.

Model runs were conducted under three conditions: (i) aerobic respiration, (ii) anaerobic nitrate reduction to nitrite, and (iii) complete denitrification from nitrate to dinitrogen gas. Under oxic conditions, the model predicted active aerobic growth when both O_2_ and NO_3_^-^ were available, with oxygen preferentially utilized as the electron acceptor. Under anoxic conditions, nitrate reduction to nitrite occurred exclusively in the absence of oxygen. To simulate full denitrification (NO_3_^-^ → N_2_), intermediate excretions of nitrite, nitric oxide, and nitrous oxide were constrained to zero, forcing complete reduction to N_2_. The resulting FBA simulations provided estimates of biomass yield and stoichiometric coupling between lactate oxidation and nitrate reduction, forming the basis for comparison with experimental growth rates and substrate consumption patterns.

## Results and Discussion

### Genomic and culture-based evidence of facultative denitrification by *Marinobacter* str. D2M19

#### Marinobacter salexigens str

D2M19 (NCBI taxonomy ID: 50741) was originally isolated from coastal seawater using chitosan particles under oxic conditions [33, 34]. Strain D2M19 is capable of aerobically respiring diverse organic carbon sources, including lactate, malate, fumarate and glycolate via *cbb3*-type (*CCoN*) and *aa3*-type (*ctaD*) cytochrome c oxidases. Its genome (Supplementary Fig. 1) also encodes a complete denitrification pathway, including cytoplasmic nitrate reductases (*narGHI*; NO_3_^⁻^ to NO_2_^⁻^), cytochrome *cd_1_* and copper-containing nitrite reductases (*nirS*; NO_2_^-^ to NO), nitric oxide reductases (*norBC*; NO to N_2_O), and nitrous oxide reductase (*nosZ*; N_2_O to N_2_). This strain is additionally predicted to be capable of assimilatory nitrate reduction to ammonia, encoding nitrate reductases (*nasA*; NO_3_- to NO_2_-) and nitrite reductase (*nirB*; NO_2_- to NH_4_+). Based on these genomic predictions, we tested whether this putative facultative anaerobe can respire nitrate as a terminal electron acceptor coupled with lactate oxidation (Supplementary Fig. 2A). Initial experiments confirmed that strain D2M19 cannot ferment lactate in the absence of an external electron acceptor. When cultures were incubated under anoxic conditions in the absence of nitrate, no growth was observed (OD_600_ reading below 0.02 during the 5-day incubation) and acetate production was minimal (<0.1mM); (Supplementary Fig. 2A). Propanoic acid, another byproduct of lactate fermentation via the acryloyl-CoA and methylmalonyl-CoA pathways [58], was not measured. In addition to the absence of bacterial growth by OD_600_ measurement, lactate and ammonia concentrations remained elevated over the incubation (Supplementary Fig. 2B), indicating lactate oxidation in this organism is strictly respiratory and requires an external electron acceptor. We also confirmed that the amended ammonium in batch cultures is used to support biosynthesis, indicating that nitrate utilization is associated with respiratory processes rather than assimilation when ammonium supply is sufficient.

In comparison with the lack of growth under lactate fermentation conditions, we observed that strain D2M19 actively respired lactate under both oxic and anoxic conditions, producing similar growth rates in both conditions (0.118 ± 0.0005 h^-1^ and 0.12 ± 0.01 h^-1^ in oxic and anoxic conditions respectively; OD_600_), despite denitrification being thermodynamically less favorable (Fig. 1A; see balanced stoichiometric equations in Table 1). In all batch incubations, fixed nitrogen source (NH_4_^+^) supported biosynthesis, ensuring nitrate utilization was reflected in respiratory processes rather than assimilatory nitrate reduction. Strain D2M19 also exhibited a decrease in specific growth rate (∼28%) under oxic conditions, with nitrate supplementation (0.085 ± 0.007 h⁻¹) when compared without nitrate supplementation (0.118 ± 0.005 h⁻¹) at 30°C (Fig. 2A,B, left two panels). Dissolved oxygen concentrations declined during exponential growth and increased again as growth slowed, due to C substrate limitation, reflecting the continuous oxygen supply (via constant stirring). Under oxic conditions, only 0.04 ± 1.64 mM of nitrate was consumed when 13.69 ± 0.29 mM of lactate was oxidized (n = 3 replicates), indicating that most respiration was aerobic, but pointing to the potential utilization of nitrate in oxic conditions (Table 2). In contrast, under anoxic conditions, growth was clearly coupled to nitrate reduction as the dominant respiration pathway, with 24 mM of nitrate respired for approximately the same amount of lactate oxidation, confirming that D2M19 is capable of denitrification. Despite relatively similar growth rates between oxic and anoxic conditions, the estimated biomass yield for denitrification was 10-20% lower than for aerobic growth according to flux balance analysis (FBA) using strain D2M19’s draft genome (Table 2). The similarity in growth rate suggests that nitrate reduction offers similar kinetic benefits as in oxic conditions, and thus that the underlying thermodynamic differences manifest in yield rather than rate. The observed stoichiometric relationship between lactate and NO_3_⁻ consumption (1.745 ± 2.38 mol NO_3_⁻ per mol lactate) was consistent with the stoichiometry predicted by FBA for denitrification (for which roughly half of the lactate is assimilated rather than oxidized), in the range between the nitrate required for complete denitrification to dinitrogen (1.2 mol NO_3_⁻ per mol lactate) and nitrate reduction to nitrite (2.7 mol NO_3_⁻ per mol lactate; Fig. 2B, Table 2). In all conditions, lactate was fully consumed (with acetate accumulation < 0.1 mM), whereas nitrate remained in excess at the end during nitrate respiration experiment (>18 mM), confirming that carbon rather than nitrate availability limited total growth. Despite equivalent initial lactate concentrations, cells assimilated approximately four times more sulfate within the anoxic incubation (0.114 mM) compared to oxic conditions (0.03 mM), possibly reflective of higher biosynthetic sulfur demand when respiring nitrate.

**Figure 2:**
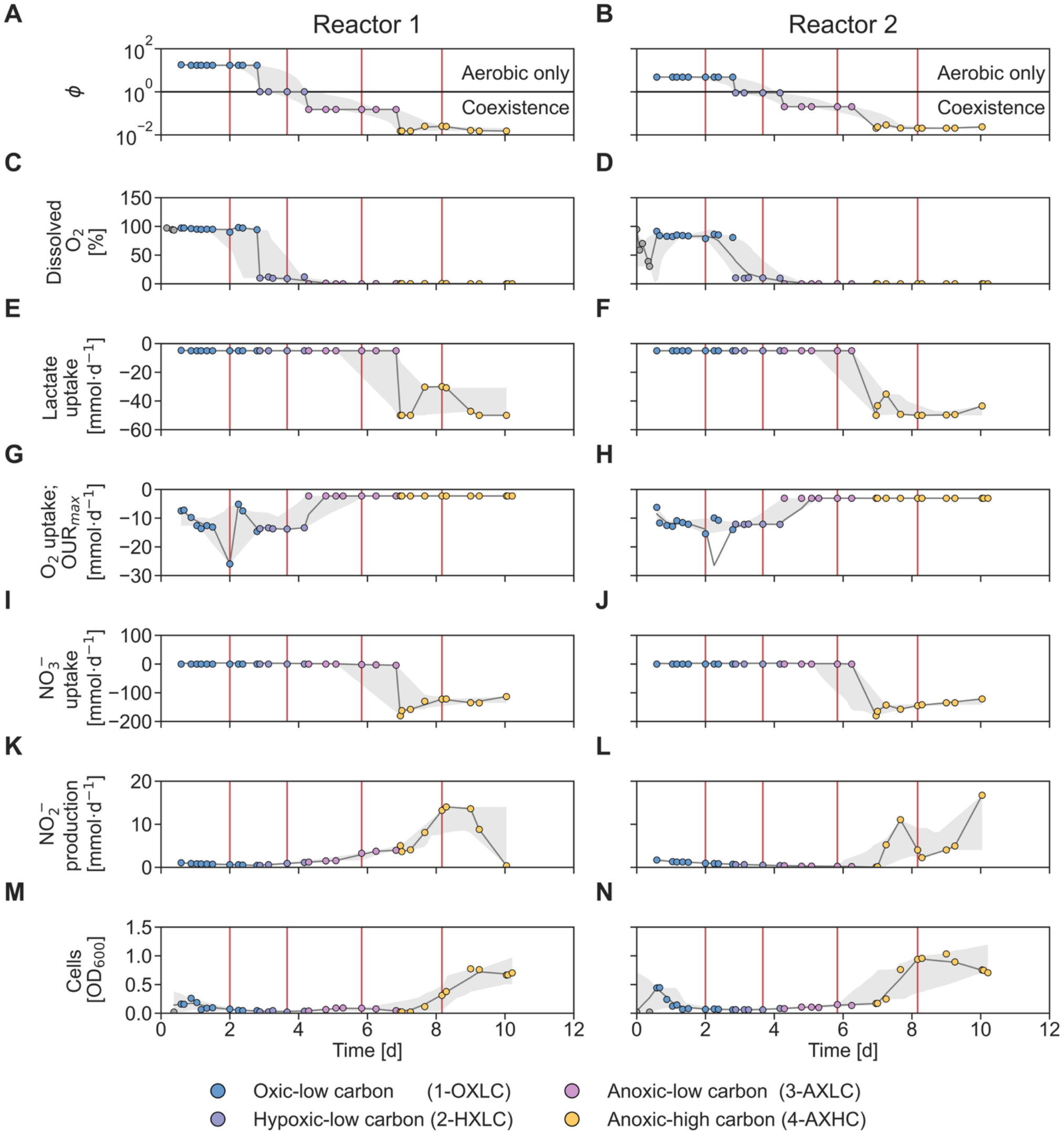
Dynamics, for two independent stirred-tank bioreactors, illustrating metabolic transitions during lactate utilization under shifting electron acceptor and carbon regimes. Time-resolved profiles show (A,B) the estimated normalized resource ratio (ϕ) indicating aerobic-anaerobic metabolic coexistence when ϕ < 1, (C,D) lactate uptake rate, (E,F) maximum oxygen uptake rate (OUR_max_), (G,H) nitrate (NO_3_^-^) uptake rate, (I,J) nitrite (NO_2_^-^) production rate, and (K,L) cell density (OD_600_). Right (R1) and left (R2) columns represent parallel chemostat experiments. Individual observations are shown as points colored to denote the oxygen and carbon supply regime. Locally weighted scatter smoothing (LOESS) was applied to the data (solid grey line) with the 95% confidence interval represented by the grey shaded region. Transcriptomic and FACS samples were collected in each nutrient regime (red vertical lines).

**Table 1:** Balanced stoichiometric reactions and corresponding standard Gibbs free energy changes (ΔG°′) for putative lactate metabolisms.

| **Metabolism** | **Balanced reaction** | **ΔG°′ (kJ mol<sup>-1</sup>)** |
|---|---|---|
| Lactate oxidation coupled to oxygen respiration | C<sub>3</sub>H<sub>5</sub>O<sub>3</sub><sup>-</sup> + 3O<sub>2</sub> → 3HCO<sub>3</sub><sup>-</sup> + 2H<sup>+</sup> | -1,296.92 |
| Lactate oxidation coupled to denitrification (NO<sub>3</sub><sup>-</sup> → N<sub>2</sub>) | C<sub>3</sub>H<sub>5</sub>O<sub>3</sub><sup>-</sup> + 12/5 NO<sub>3</sub><sup>-</sup> + 2/5 H<sup>+</sup> → 3HCO<sub>3</sub><sup>-</sup> + 6/5 N<sub>2</sub> + 6/5 H<sub>2</sub>O | -1,244.83 |
| Lactate oxidation coupled to nitrate reduction to nitrite (NO<sub>3</sub><sup>-</sup> → NO<sub>2</sub><sup>-</sup>) | C<sub>3</sub>H<sub>5</sub>O<sub>3</sub><sup>-</sup> + 6NO<sub>3</sub><sup>-</sup> → 3HCO<sub>3</sub><sup>-</sup> + 6NO<sub>2</sub><sup>-</sup> + 2H<sup>+</sup> | -776.10 |
| Lactate disproportionation (lactate → propionate + acetate) | C<sub>3</sub>H<sub>5</sub>O<sub>3</sub><sup>-</sup> → 4/6 C<sub>3</sub>H<sub>5</sub>O<sub>2</sub><sup>-</sup> + 2/6 C<sub>2</sub>H<sub>3</sub>O<sub>2</sub><sup>-</sup> + 2/6 HCO<sub>3</sub><sup>-</sup> + 2/6 H<sup>+</sup> | -48.16 |
| Acetogenic lactate fermentation (lactate → acetate) | C<sub>3</sub>H<sub>5</sub>O<sub>3</sub><sup>-</sup> → 3/2 C<sub>2</sub>H<sub>3</sub>O<sub>2</sub><sup>-</sup> + 1/2 H<sup>+</sup> | -41.29 |
| Lactate oxidation | C<sub>3</sub>H<sub>5</sub>O<sub>3</sub><sup>-</sup> + 2H<sub>2</sub>O → C<sub>2</sub>H<sub>3</sub>O<sub>2</sub><sup>-</sup> + HCO<sub>3</sub><sup>-</sup> + 2H<sub>2</sub> + H<sup>+</sup> + 4e<sup>-</sup> | 66.08 |

**Table 2:** Results of the metabolic budgets relative to 10mM lactate utilization compared to data. FBA: Units are in mmol gDW^-1^ h^-1^. Data: Substrate uptake and secretion amounts are from IC results, subtracting final from initial amounts. Biomass carbon is from cell count results, assuming a X:X cell carbon quota. Additional notes: FBA suggests 0.1 mmol gDW^-1^ h^-1^ of SO_4_^2-^ uptake for each 10 mmol gDW^-1^ h^-1^ units of lactate uptake.

|  |  | **Uptake<br>(mM; mmol gDW-1 h-1 for FBA)** |  |  |  | **Secretion<br>(mM; xx for FBA)** |  |  | **Biomass carbon (mM C)<br>(=Lactate\*3 – CO<sub>2</sub>)** | **Carbon yield (Biomass/Lactate/3)** | **Relative growth rate** |
|  |  | **Lactate** | **O<sub>2</sub>** | **NO<sub>3</sub><sup>-</sup>** | **NH<sub>4</sub><sup>+</sup>** | **CO<sub>2</sub>** | **NO<sub>2</sub><sup>-</sup>** | **N<sub>2</sub>** |  |  |  |
|---|---|---|---|---|---|---|---|---|---|---|---|
| **FBA** | Aerobic | 10 | 11 |  | 4.8 | 11.7 |  |  | 18.3 | 0.61 | 1 (scaled) |
|  | Nitrate reduction<br>(NO<sub>3</sub><sup>-</sup> to NO<sub>2</sub><sup>-</sup>) | 10 |  | 26.5 | 4.3 | 13.7 | 26.5 |  | 16.3 | 0.54 | 0.88 (12% reduction from aerobic growth) |
|  | Denitrification<br>(NO<sub>3</sub><sup>-</sup> to N<sub>2</sub>) | 10 |  | 12.2 | 3.8 | 15.6 |  | 6.1 | 14.4 | 0.48 | 0.78 (22% reduction from aerobic growth) |
| **Data (Batch)** | Oxic<br>(“O<sub>2</sub>”) | -13.04 ± 0.13 |  | 0 ± 0 |  |  |  |  |  |  |  |
|  | Oxic with NO<sub>3</sub><sup>-</sup><br>(“NO<sub>3</sub><sup>-</sup>+ O<sub>2</sub>”) | -13.69 ± 0.29 |  | -0.04 ± 1.64 |  |  |  |  |  |  |  |
|  | Anoxic with NO<sub>3</sub><sup>-</sup><br>(“NO<sub>3</sub><sup>-</sup> ”; only) | -13.91 ± 0.12 |  | -23.71 ± 3.3 |  |  |  |  |  |  |  |

We further tested how differences in oxygen availability influenced the observed nitrate reduction by performing a second series of batch culture incubations where the medium-to-flask ratio was increased (ratio = 2:5 from 1:5 in the initial experiments) and oxygen supply was varied by modulating the agitation speed on the shaker (0 and 200 rpm; n = 3 replicates) under atmospheric conditions (Supplementary Fig. 3). In this second series of experiments, the liquid volume was doubled for the same flask size, reducing the oxygen mass transfer rate by at least 50%, and so oxygen availability may have become limiting, potentially leading to anoxic conditions. Nitrate reduction was observed under both conditions, confirming that strain D2M19 can utilize nitrate even when oxygen is available. The extent of nitrate reduction was negatively correlated with oxygen supply. Under the lower oxygen supply (0 rpm, shaking), approximately 40 mM nitrate was reduced per 25 mM lactate consumed after 2 days, consistent with the stoichiometry estimated from the FBA for denitrification (Table 2), whereas at the higher oxygen supply rate (200 rpm), nitrate reduction decreased to 18 mM for a similar amount of lactate consumed (25 mM), lower than the amount of nitrate needed for all of the lactate to be oxidized with nitrate according to FBA (Table 2). From this, we inferred that the fraction of lactate consumed by aerobic respiration increased with oxygen supply from 2.5 ± 2.7% at 0 rpm to 58.3 ± 3.3% at 200 rpm.

A greater fraction of the reduced nitrate was recovered as nitrite under the higher oxygen supply (74.4 ± 5.2%) compared to the lower supply (65.4 ± 3.4%). As incomplete denitrification has a higher demand for nitrate than the complete pathway (Table 2), the decreased nitrate consumption with the greater fraction of nitrite production at the elevated oxygen supply may indicate a shift in the denitrification modularity in response to the change in conditions, suggesting that oxygen availability may mediate the pathway length of denitrification carried out by D2M19, consistent with inferences of bulk denitrifier community response to oxygen in OMZs [59].

### Chemostat experiments: Characterizing co-existence of aerobic and anaerobic metabolism according to O_2_:C supply

To investigate the physiological transitions between oxygen- and nitrate-based respiration in strain D2M19 we conducted chemostat experiments under controlled gradients in oxygen and carbon supply, guided by theoretical predictions from a virtual chemostat [26]. Specifically, we used the normalized resource ratio φ to relate the chemostat-controlled supply rates of lactate and oxygen to the estimated demand of both substrates for aerobic lactate oxidation to ensure that we subjected the culture to oxic and anoxic conditions (Methods, Table 2). Two replicate continuous cultures were initially maintained for two days under low-carbon, fully oxic conditions (DO: > 90% air saturation) and then progressively transitioned to hypoxic (DO: 10% air saturation) and ultimately an anoxic state (DO: < 1% air saturation) by day 6 (Supplementary Fig. 5, Fig. 3 A, B). To ensure strongly oxygen-limited conditions, lactate and nitrate concentrations were then increased tenfold (Methods). Samples were collected at defined time intervals corresponding to four physiological regimes: 1) oxic-low carbon (1-OXLC; day 0-3), 2) hypoxic-low carbon (2-HXLC; day 3-4), 3) anoxic-low carbon (3-AXLC; day 4-7), and 4) anoxic-high carbon (4-AXHC; day 7-10). In the first three low carbon regimes, steady-state cell densities stabilized at about 10^7^-10^8^ cells mL^-1^ (OD_600_ ≈ 0.05; carbon inflow rate = 3.47 µmol min^-1^; nitrate inflow = 13.8 µmol min^-1^). When lactate inflow was increased tenfold (regime 4-AXHC regime), cell density rose to about 10^10^ cells mL^-1^ (OD_600_ = 0.75-1.0; Fig. 3M), indicating that carbon availability, rather than electron acceptor availability, was the primary factor limiting biomass yield in the first three regimes. In regime 4, the inflow rates of NH_4_^+^ (5 mM) and SO_4_^2-^ (1mM) were not increased (Methods; Table 3), and since NH_4_^+^ was depleted while SO_4_^2-^ remained abundant (Supplementary Fig. 4), it is likely that nitrate was also used for assimilation to support the two orders of magnitude increase in cell abundance, which we accounted for in our interpretation of the results. Fluorescence microscopy revealed instances of DAPI-stained cell clusters surrounded by lectin (wheat germ agglutin, WGA) stained capsular and extracellular polysaccharides (EPS), in both reactors, indicating a tendency toward cellular aggregation. Aggregated cells in EPS appeared more pronounced under regime 1 (oxic-low carbon 1-OXLC) compared to regime 4 (anoxic high carbon; 4-AXHC) conditions (Supplementary Fig. 5).

**Figure 3:**
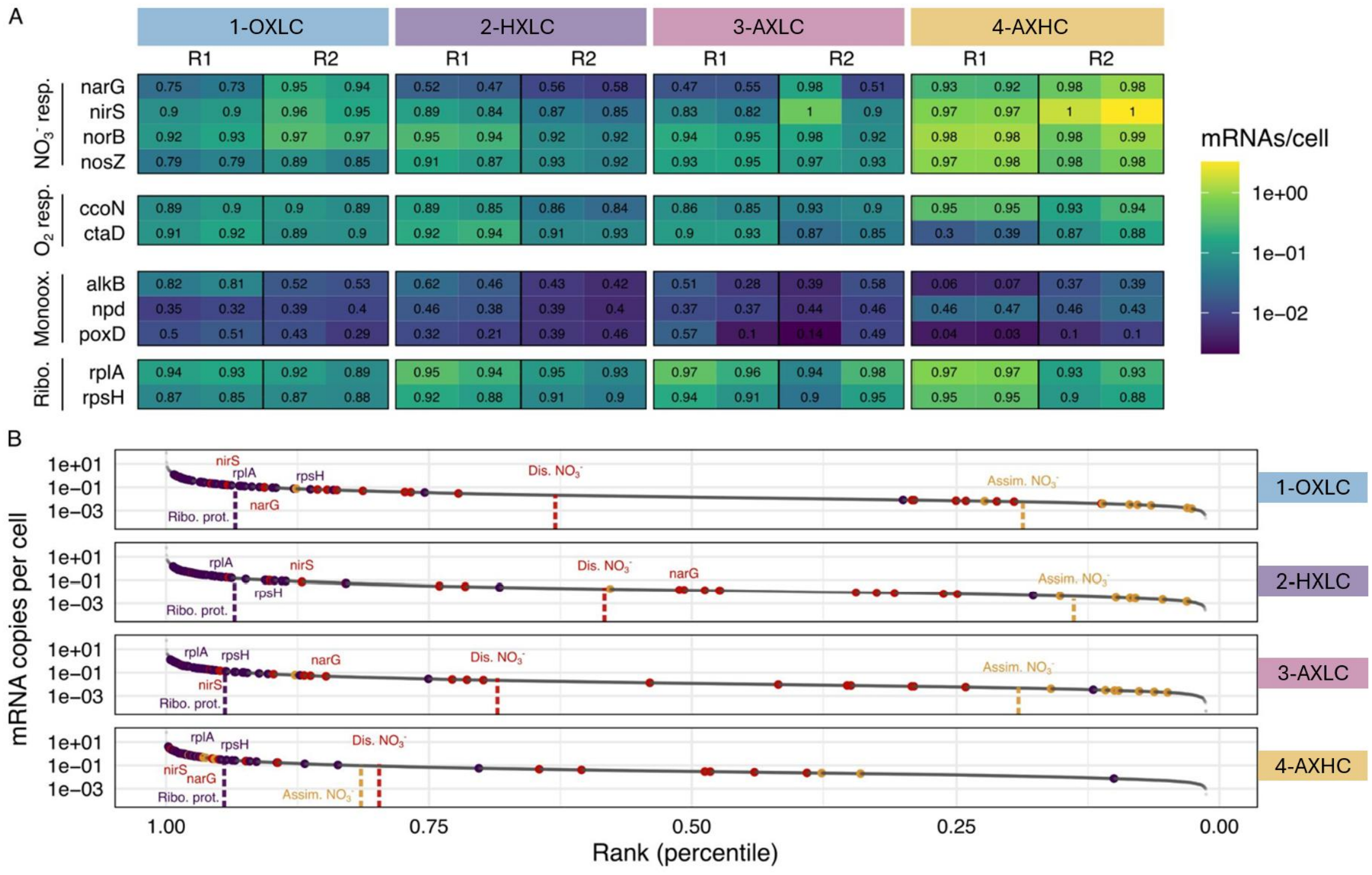
Gene expression in *Marinobacter* sp. D2M19. (A) Per-cell normalized absolute expression of select respiratory and oxygen-related genes (rows) in *Marinobacter* sp. D2M19 across the bioreactor replicates (R1 and R2). The two columns shown represent the two technical replicates (separate RNA extractions). Transcript counts were quantified with kallisto and normalized based on foreign spike-in controls. Note that the heatmap scale is log10-scaled. Text values report percentile rank (i.e., column normalized percentile). (B) Rank abundance curve of D2M19 gene expression at each timepoint, averaging across reactors R1 and R2 and replicates (n=2). Each point represents a gene, with select genes colored by broad metabolic category (orange= dissimilatory nitrate reduction; red=assimilatory nitrate reduction, purple=ribosomal proteins). Colored dotted lines mark the mean rank for the select categories.

**Table 3:** Time-resolved operating conditions (reactor, phase, time, timepoint, dissolved oxygen setpoint, and carbon inflow), respiratory demand and capacity (respiratory demand, maximum oxygen uptake rate), and measured net molar rates (mmol d⁻¹) of key substrates and products, including lactate, nitrate, nitrite, ammonium, and sulfate (mean ± SD). The normalized resource ratio Φ (non-dimensional) quantifies the ratio of supply to demand for aerobic heterotrophy [26], with Φ < 1 indicating conditions under which stable aerobic-anaerobic metabolic coexistence is predicted. Values are shown for corresponding regimes (regime 1 = 1-OXLC, regime 2 = 2-HXLC, regime 3 = 3-AXLC, regime 4 = 4-AXHC), enabling comparison of metabolic flux partitioning between replicate chemostats.

| **Metadata** |  |  |  |  |  |  | **Molar Rates<br>(mmol·d<sup>-1</sup>)** |  |  |  |  |  | **Resource Ratio Metric** |
| **Reactor** | **Regime** | **Time (h)** | **Time point** | **DO<sub>set</sub>** | **Carbon<sub>in</sub>** | **R<sub>demand</sub>** | **O<sub>2</sub> uptake (OUR<sup>max</sup>)** | **Lactate uptake** | **NO<sub>3</sub><sup>-</sup> uptake** | **NO<sub>2</sub><sup>-</sup> prod** | **NH<sub>4</sub><sup>3+</sup> uptake** | **SO<sub>4</sub><sup>2-</sup> uptake** | **Φ** |
|---|---|---|---|---|---|---|---|---|---|---|---|---|---|
| R1 | 1 | 48 | T7 | high | low | 3 | -11.78 ± 5.41 | -4.97 ± 0.08 | 0.00 ± 0.00 | 0.73 ± 0.18 | -2.18 ± 0.07 | -0.04 ± 0.01 | 17.23 ± 0.29 |
| R1 | 2 | 88 | T13 | mid | low | 3 | -13.58 ± 0.18 | -5.00 ± 0.00 | 0.00 ± 0.00 | 0.77 ± 0.26 | -2.07 ± 0.03 | -0.04 ± 0.00 | 1.01 ± 0.00 |
| R1 | 3 | 140 | T18 | low | low | 3 | -2.27 ± 0.01 | -5.00 ± 0.00 | -1.50 ± 1.64 | 2.54 ± 1.14 | -1.92 ± 0.14 | -0.04 ± 0.01 | 0.15 ± 0.00 |
| R1 | 4 | 196 | T25 | low | high | 3 | -2.27 ± 0.00 | -41.19 ± 9.40 | -130.76 ± 13.28 | 8.89 ± 4.84 | -2.46 ± 0.10 | -0.12 ± 0.08 | 0.02 ± 0.00 |
| R2 | 1 | 48 | T7 | high | low | 3 | -11.64 ± 2.26 | -5.00 ± 0.00 | 0.00 ± 0.00 | 1.12 ± 0.29 | -2.04 ± 0.11 | -0.02 ± 0.01 | 4.84 ± 0.00 |
| R2 | 2 | 88 | T13 | mid | low | 3 | -12.12 ± 0.04 | -5.00 ± 0.00 | 0.00 ± 0.00 | 0.54 ± 0.10 | -1.93 ± 0.08 | -0.03 ± 0.03 | 0.90 ± 0.00 |
| R2 | 3 | 140 | T18 | low | low | 3 | -3.06 ± 0.00 | -5.00 ± 0.00 | 0.00 ± 0.00 | 0.26 ± 0.05 | -1.74 ± 0.07 | -0.00 ± 0.01 | 0.20 ± 0.00 |
| R2 | 4 | 196 | T25 | low | high | 3 | -3.06 ± 0.00 | -46.75 ± 5.18 | -139.80 ± 10.20 | 6.91 ± 4.76 | -2.39 ± 0.27 | -0.11 ± 0.06 | 0.02 ± 0.00 |

We then tested the ecological theory by estimating the normalized resource ratio φ in the reactors and comparing it to other reactor data. Specifically, we calculated φ for each reactor and each regime from the calculated oxygen supply rate, the lactate supply rate, and the stoichiometry of oxygen and lactate demand estimated by FBA for strain D2M19 (Fig. 2, Methods; Eqn. 3, Tables 2 and 3). When φ > 1, aerobic respiration should dominate and oxygen should accumulate, whereas when φ < 1, aerobic-anaerobic metabolic coexistence is predicted because the oxygen supply is insufficient to aerobically oxidize all of the carbon supplied [26]. Measurements were broadly consistent with the predictions. In regime 1 (1-OXLC), φ > 1 in both reactors, and oxygen accumulated to 100% saturation (Fig. 2, Supp Fig. 4). In the hypoxic regime (2-HXLC), φ was approximately equal to 1, indicating that oxygen supply was roughly balanced with the demand required to aerobically oxidize all supplied lactate. Under these conditions, oxygen availability is expected to be sufficient to sustain aerobic metabolism and to not accumulate. Chemostat data was again consistent with this prediction, with similar estimates of the oxygen utilization rate (OUR^max^, an upper bound; Methods, Eqn. 2) in both regimes (12-14 mmol d^-1^; Table 3), and with oxygen depleted to about 10% saturation (Fig. 2, Table 3).

However, in departure from simple theory, yet consistent with our earlier batch culture experiments, both the oxic and hypoxic chemostat regimes showed low rates of nitrite production, roughly 1 mmol d^-1^, indicating low rates of nitrate respiration to nitrite with low carbon supply (Table 3). (nitrate drawdown in these regimes was not detectable using our methods because of the large bulk concentrations.) Though our calculated OUR^max^ was sufficient for 100% aerobic respiration of the lactate, it exceeded the FBA estimate of O_2_ demand by a factor of two (Tables 2 and 3), suggesting that twice as much oxygen was utilized than FBA estimated. This discrepancy may reflect that the OUR estimates the maximum, rather than the realized, uptake rate, or that the FBA overestimates metabolic efficiency. In any case, the uncertainty means that our calculations are also consistent with concurrent anaerobic respiration in regimes 1 and 2. We used the measured nitrite production rates in the chemostat to estimate a lower bound on the fraction of anaerobic respiration. Based on the redox stoichiometry for nitrate reduction to nitrite, the observed nitrite production rate equates to roughly 0.1-0.2 mmol d^-1^ lactate consumption, suggesting that a minimum 2-4% of the lactate consumed was respired using nitrate in both the oxic and hypoxic regimes (Table 3). This fraction may be higher if more nitrate was consumed and reduced further along the denitrification pathway.

In the last two of the four regimes (3-AXLC and 4-AXHC), we calculated φ values < 1, predicting anoxic conditions in both. Indeed, dissolved oxygen saturation was determined to be below 1% in both reactors (Table 3). In the low carbon anoxic conditions (regime 3), we calculated φ ≈ 0.2 (Fig. 2, Table 3). In the high carbon anoxic conditions (regime 4), this decreased to φ ≈ 0.02, reflecting the 10-fold increase in lactate supply. This predicts that 80% of the lactate should be respired anaerobically in regime 3, and 98% respired anaerobically in regime 4. Because we changed φ in regime 4 by increasing lactate supply, rather than decreasing the oxygen supply, oxygen uptake OUR^max^ was constant in both anoxic regimes (2.3 mmol d^-1^ in the first chemostat for both regimes and 3.1 mmol d^-1^ in the second; Table 3), and given the continued oxygen depletion, it is likely that some lactate was respired aerobically in both regimes. The measured nitrite production was substantial in both regimes, and nitrate consumption was detectable in regime 4, indicating substantial anaerobic respiration. As above, we estimated a lower bound on the fraction of anaerobic respiration from the nitrite production. For the low carbon regime 3, this lower bound was about 1% or 8% (reactors R1 and R2, respectively; Table 3). This is significantly lower than the 80% of anaerobic respiration predicted (from φ = 0.2), but reduction of nitrate further along the denitrification pathway, undetectable in our experiment for regime 3, would substantially increase this fraction. Indeed, in regime 4, where nitrate was detectable, we observed a greater than 10-fold increase in nitrate consumption relative to nitrite produced, indicating that the majority of the nitrate was reduced further along the denitrification pathway to downstream N intermediates or dinitrogen gas (not measured). These nitrate consumption rates are sufficient for 100% anaerobic respiration in regime 4 (Table 3), even though, as noted above, some of this nitrate was also likely assimilated given the likely NH_4_^+^ limitation (Supplementary Figure 4). Thus, measurements indicate both aerobic and anaerobic respiration in anoxic regimes 3 and 4.

Overall, bulk chemical data from the chemostat experiments captured the co-occurrence of aerobic and anaerobic respiration by D2M19. Measurements indicate that aerobic vs. anaerobic respiration rates were largely consistent with the calculations of φ, suggesting that resource ratio theory is applicable to understanding the metabolic partitioning of a facultative population. Across all four regimes, OUR^max^ declined while nitrate consumption and nitrite production increased, consistent with the predicted changes in φ. This indicates that the D2M19 population was able to regulate itself in response to varying supply ratios of oxygen to carbon, transitioning from predominantly, but not exclusively, aerobic respiration to predominantly, but not exclusively, anaerobic respiration with nitrate, without fully abandoning either respiratory pathway. In this way, the observations denote a qualitative departure from the simple resource ratio theory: while the theory predicts aerobic-anaerobic coexistence when O_2_ is limiting (φ < 1), it predicts solely aerobic respiration when O_2_ is abundant (φ > 1), but observations indicate low levels of anaerobic respiration in these conditions.

Having analyzed the dynamics using bulk chemical data, we next used quantitative transcriptomics to test for population-wide metabolic shifts from cells collected from discrete time points across the four regimes, with two technical replicates per chemostat reactor. We inquired whether the genes for aerobic and anaerobic metabolism were co-expressed within the D2M19 population, and to what degree, by quantifying the absolute differences in expression between each of the four regimes. Quantitative RNA-seq, was conducted utilizing two internal mRNA standards at a known copy number prior to library preparation [44, 45] (see Methods). This approach enabled enumeration of absolute transcript abundances for key metabolic genes opposed to relative abundances using conventional RNAseq. Here, we focused on four categories of genes: 1) genes for terminal oxidases, indicative of aerobic respiration, 2) dissimilatory denitrification genes, indicative of nitrate reduction 3) monooxygenase genes, because their oxygen requirement indicates that oxygen has been taken into the cell, and 4) ribosomal protein genes as “housekeeping” genes to provide a benchmark for the quantification of absolute expression levels (see Materials and Methods).

These analyses revealed continuous expression of denitrification-related genes across all four regimes under both oxic and anoxic conditions, with some of the expression levels modulated broadly by φ. Under regime 1 (1-OXLC), transcripts encoding the first step of the denitrification pathway in strain D2M19, represented by the nitrate reductase subunit *narG*, showed similar expression as aerobic cytochrome c oxidases, *ccoN* (cytochrome *cbb3*) or *ctaD* (cytochrome *aa3*), and highly expressed housekeeping genes (ribosomal proteins *rplA* and *rpsH*; Fig. 3A). The expression of *narG* was substantial under fully oxic conditions (regime 1; 1-OXLC). The persistence of high *narG* and *nir*S transcripts under oxic conditions is consistent with reports from other facultative denitrifiers, such as *Paracoccus* [60] and *Pseudomonas* [61, 62]. Denitrification has also been observed in continuous-culture experiments in which nitrate reduction occurred before complete oxygen depletion [63]. In this study, we observed high expression of the FNR-family regulator *fnr* in the fully oxic regime (1-OXLC; Supplementary Fig. 6), despite the established role of FNR as a regulator of anaerobic gene expression [64–66]. These results suggest a capacity for oxygen-responsive regulation even before oxygen becomes limiting.

To estimate the proportion of total transcriptional effort devoted to anaerobic respiration within the population, we ranked all transcripts by their absolute abundance across the four conditions (Fig. 3C). Unlike differential expression approaches, such as DESeq2 [49], which identify genes with statistically significant changes in relative abundance (reported as log_2_ fold changes), our rank-based analysis captured shifts in transcriptome allocation and prioritization across functional pathways. This distinction is particularly relevant for the hypothesized co-expression of aerobic and anaerobic metabolisms, where both pathways may remain highly expressed simultaneously, even if their relative differences are modest and not associated with large fold changes. DESeq2 analyses were performed in parallel (Supplementary Fig 6). During the first three regimes where calculations of φ and the bulk chemical data indicates aerobic respiration was either dominant (90-100% in regimes 1 and 2) or prevalent (20% in regime 3), the rank of transcripts associated with dissimilatory nitrate reduction were relatively high, with a broad range (mean 60th percentile, ranging from ∼50th to the 95th percentile; Fig. 3B). This high range provides further evidence that nitrate respiration was active within the population in these three regimes, despite the presence of oxygen. Expressions of *narG* and *nirS* were on par with the expression of housekeeping genes (e.g., ribosomal proteins *rpsH* and *rplA*) (Fig. 3B).

Gene expression patterns were more similar between regimes 2 and 3 (hypoxic-low carbon and anoxic-low carbon) than between regimes 1 and 2 or between regimes 3 and 4. Because of this, we may best consider them as ‘transition’ regimes exhibiting transient gene expression patterns, in contrast to regimes 1 and 4, which may be interpreted as oxic and anoxic end-members. In both regimes 2 and 3, quantitative transcript abundances, normalized to rank abundance (percentile), indicated a differential response between oxygen-related (terminal oxidases and monooxygenases) and denitrification pathway gene expression. Relative to regime 1 (1-OXLC), the percentile-based rank abundance of the monooxygenase genes *alkB* and *poxD* was substantially lower in both transition regimes (*alkB* rank decreased by 28 percentile and 34 percentile in regimes 2 and 3, respectively, and *poxD* decreased by 20 percentile and 25 percentile). However, the rank of *npd* expression was about 12 percentile higher than in regime 1 in both transition regimes. The aerobic terminal oxidase genes *ccoN* and *ctaD* remained relatively stable: the percentile expression of *ccoN* decreased from regime 1 by 4 percentile and 1 percentile in regimes 2 and 3, respectively, and *ctaD* rank was 2 percentile higher in regime 2 and 2 percentile lower in regime 3, suggesting that the transcriptional capacity for aerobic respiration was retained despite hypoxic and anoxic conditions.

In contrast, denitrification gene expression exhibited comparatively modest changes, with some unexpected: *narG* (dissimilatory nitrate reductase), *nirS* (dissimilatory nitrite reductase), and *norB* (nitric oxide reductase) transcript abundances were at a lower percentile than those of regime 1 by about 36 percentile, 7 percentile, and 2 percentile, respectively, in regime 2, and by 25 percentile, 4 percentile, and 3 percentile in regime 3. We note that the unexpected decrease in *narG* was not consistent, with R2 exhibiting substantial variability in regime 3 (Fig. 3). In contrast, *nosZ* (nitrous oxide reductase) expression was higher than in regimes 2 and 3 -- about 9 percentiles and 14 percentiles higher, respectively -- compared to regime 1. The relative increase in *nosZ* expression may point to the potential for a shift from earlier to later stages of denitrification becoming predominant, indicating a change to the architecture of denitrification modularity. However, overall, the changes in gene expression in these transition regimes are not consistent with the chemical data, which indicated substantially more anaerobic respiration in regime 3, and steadily increasing concentrations of nitrite (Supp. Fig. 4). This inconsistency may point to the fact that denitrification may be regulated translationally and not transcriptionally. For example, the proportional decrease in *narG* transcript abundance does not necessarily indicate a corresponding decrease in nitrate reductase protein abundance or nitrate reduction, as respiratory enzymes may persist from previous growth conditions or be regulated at translational and post-translational levels, as previously observed [67–69]. Future studies combining transcriptomic and proteomic analyses will help resolve the discrepancy between the decrease in narG expression and the inferred increase in nitrate reduction. In summary, the quantitative gene expression observations indicate that the shift to the transition regimes (regimes 2 and 3) affected oxygen-dependent metabolic functions, such as *alkB* and *<u>poxD</u>*, more strongly than the denitrification machinery, with D2M19 population potentially retaining the capacity for both aerobic and nitrate-based respiration.

**Figure 4:**
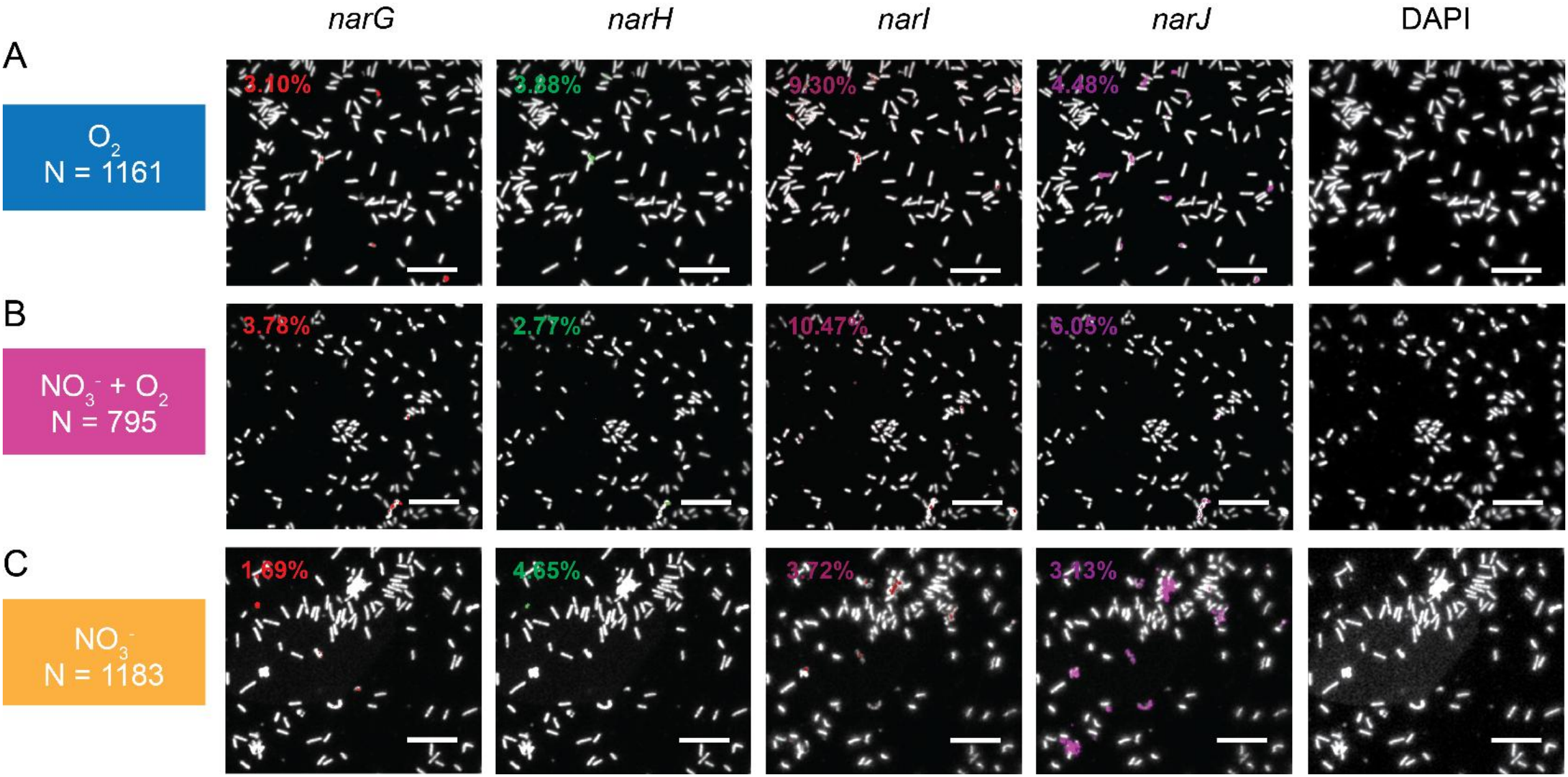
Expression of four subunits of the membrane bound nitrate reductase (*nar*) gene transcripts under varying oxygen and nitrate conditions under batch incubation. Fluorescent in situ hybridization (FISH) analysis of *Marinobacter* sp. D2M19 shows single cell mRNA expression patterns of *narG*, *narH*, *narI*, and *narJ* transcripts under three environmental conditions: (A) oxic (“O_2_” only), (B) oxic with nitrate reduction (“NO_3_^-^ + O_2_” ; 40 mM nitrate), and (C) anoxic (“NO_3_^-^”; 40 mM nitrate). For each condition, representative fields of view are shown for each transcript (columns), alongside the corresponding DAPI-stained cells (rightmost column). ‘N’ indicates the total number of cells analyzed, and the percentage of cells positive for each transcript is annotated within each panel.

Under the most oxygen-limiting, high-carbon conditions (regime 4; 4-AXHC), transcript abundances of all four denitrification genes (*narG, nirS, norB*, and *nosZ*) increased substantially relative to regimes 1-3 (Fig. 3A). For example, *narG* expression was 13 percentiles higher than regime 1, and 52 percentiles higher than regime 3. This shift was also reflected in the relative abundance ratio of *ctaD* versus *narG* transcripts. On average, the *ctaD/narG* mRNA per cell expression ratio decreased from 5.29 under regime 3 to 0.12 under regime 4. This decrease was particularly pronounced in R1, where *ctaD* rank percentile declined from approximately ∼0.9 to ∼0.3, while *narG* rank percentile increased. Thus, although both regimes 3 and 4 were anoxic, the transcriptional response more strongly shifted towards denitrification under the high-carbon conditions of regime 4. This is consistent with the resource ratio model prediction that approximately 98% of lactate oxidation should be anaerobically respired (φ ≈ 0.02).

Despite severe oxygen limitations, the *ccoN* transcripts remained detectable. This is consistent with observations in other metabolically flexible bacteria, where cbb₃-type cytochrome c oxidases are expressed under oxygen-limited conditions because they have a high affinity for oxygen and support aerobic respiration at low oxygen concentrations. They also play a role in DMSO-dependent anaerobic respiration in *Rhodobacter* [70], electrode respiration in *Shewanella* [71], and dissimilatory nitrate respiration in *Pseudomonas* [72, 73]. In *P. aeruginosa*, *Cbb₃*-type cytochrome *c* oxidases possibly perform dual roles based on the environment. They drive energy conservation via O_2_ reduction under oxic conditions and correlate with NO accumulation and cell elongation under denitrifying conditions [73]. The *cbb3* promoters has also been reported to be induced by NO_2_^-^ concentrations, suggesting that Cbb_3_ cytochrome *c* oxidases may contribute to maintaining respiratory function under respiratory stress [74]. The persistence of *ccoN* transcripts under anoxic conditions suggests that D2M19 population maintains the transcriptional capacity for cbb₃-type oxidase production, supporting aerobic respiration under oxygen limitation. The possibility of its additional roles in anaerobic respiration, in D2M19 population, remains to be tested.

Together, these results demonstrate that at the population level, strain D2M19 maintains dual respiratory strategies across fluctuating carbon to oxygen ratios, engaging in both oxygen and nitrate respiration concurrently, with the degree of anaerobic respiration increasing substantially when oxygen was limiting relative to lactate.

### Characterizing co-existence of aerobic and anaerobic metabolism at the single-cell level

Quantitative transcriptomics revealed simultaneous gene expression of aerobic and anaerobic respiration at the level of the population. However, these analyses do not inform how different respiratory strategies are distributed within the population. For preliminary assessment of possible cell-specific phenotypic heterogeneity in denitrification gene expression, we used sequential single molecule fluorescence in situ hybridization (seqFISH) [41, 75]. Custom-designed mRNA-targeted FISH probes targeting the nitrate reductase complex (*narG*, *narH*, *narI*, and *narJ*) were used to screen individual D2M19 cells harvested from mid-exponential phase of batch cultures incubated under three distinct conditions mimicking our chemostat experiments (as shown in Fig. 1A): oxic (labeled as “O_2_”), oxic with nitrate supplementation (“O_2_ + NO_3_^-^”), and strictly anoxic with nitrate supplementation (“NO_3_^-^ only”). Complementary RT-PCR analyses on bulk RNA extracts from these incubations confirmed expression of *nar* genes in conditions where nitrate was provided, independent of oxygen levels, with the strongest and most consistent expression observed under the strictly anoxic conditions (Supplementary Fig. 7).

In batch incubation, at the single-cell level, a subset of cells exhibited detectable expression of *nar* genes, confirming transcriptional heterogeneity within the population (Fig. 4; Supplementary Table 1). Under the oxic conditions with no nitrate, measurable levels of expression were detected for all *nar* genes, with *narG* and *narJ* expressed in ∼3.10% and 4.48% of cells, respectively. Under the oxic conditions with nitrate (nitrate drawdown = 0.04 ± 1.64 mM; O_2_ + NO_3_^-^; Fig. 2B), *narG* and *narJ* expressed in ∼3.78% and 6.05% of cells, respectively. A faint band was also visible, for *nar* transcripts, under these conditions in the RT-PCR analyses (Supplementary Fig. 7). Under anoxic conditions with nitrate (nitrate drawdown = 24 mM; NO_3_^-^; Fig. 2B), the proportion of single cells expressing *narG* and *narJ* decreased to ∼1.69% and 3.13%, respectively, despite the strongest *nar* transcript signal being observed under these conditions in the RT-PCR analysis (Supplementary Fig. 7). These observations suggest that the seqFISH measurements provide a conservative estimate of the fraction of *nar*-expressing cells, as detection at the single-cell level depends on sufficient transcript abundance for probe hybridization and signal detection, image quality, and accurate assignment of RNA spots to individual cells (Methods; [75]).

To account for the conservative nature of single-cell transcript detection, we classified a cell as *nar*-positive when transcripts from any of the targeted *narGHIJ* genes were detected (Supplementary Table 1). Under strictly oxic conditions, the persistence of low-frequency *nar* gene (either of the subunits) expression (∼14.73% of cells), independent of nitrate availability, at first glance seems to suggest that a small number of individual cells maintain transcriptional readiness for nitrate respiration despite the dominance of oxygen as the terminal electron acceptor. Under anoxic conditions, the lower frequency of *nar* expression (∼9.38%), despite the population’s larger reliance on nitrate respiration, seems to imply that the same subpopulation carries out the bulk of nitrate respiration, perhaps with the remainder of cells still primed for oxygen utilization. However, this interpretation does not account for fundamental constraints on bacterial mRNA abundance and turnover. Our quantitative bulk transcriptomic data normalized on a per-cell basis indicates that D2M19 cells contain only ∼150-1000 total mRNA molecules at any given time, (not accounting for polycistronic transcripts), consistent with previously published estimates [44], and over 3000 genes are detectable in each treatment. This discontinuity can be explained by the rapid turnover of transcripts, the co-existence of transcriptionally distinct subpopulations, or stochastic transcription initiation, which can generate cell-to-cell heterogeneity in transcript abundance even in the absence of stable metabolic subpopulations [76].

To account for the impact of turnover, we estimated the percentages of cells actively expressing *nar* genes using a simple model applied to the bulk transcriptome data from our chemostat experiments. Specifically, to establish quantitative expectations for transcript detection at the single-cell level under a conservative null hypothesis in which no stable metabolic subpopulations exist, we modeled intracellular mRNA abundance using a negative binomial distribution, as has been shown in prior studies [55]. In this model, we assume 500 mRNAs/cell, which approximates the mean sample’s per-cell mRNA total. Based on this, we can estimate the probability of at least 1 mRNA molecule for a given gene being present in a cell at an arbitrary time given a frequency empirically derived from the bulk transcriptome data. This per-cell probability is then transferrable to a percentage of cells within a population, assuming that all cells in the population are equivalent. If observed percentages of mRNA expression of single cells from seqFISH (batch incubation; as shown in Fig.4) are lower than the percentage expected from this model, we may infer that regulatorily distinct subpopulations exist, that some cells have many more mRNAs than expected and most cells have fewer. Plugging in the values for *narGHIJ* from the bulk transcriptome data, for the first three chemostat regimes under low carbon condition (1-OXLC through 3-AXLC), we obtain an expected range of 1-8% of cells to have an mRNA molecule of *narGHIJ* at any given point (Supplemental Fig. 8B). Our seqFISH estimates, from batch incubations, were higher than this range (14% for the two oxic batch cultures “O_2_” and “O_2_ + NO_3_^-^“) indicating that the population was homogenous in the first three chemostat regimes, with only stochastic intracellular mRNA expression. In contrast, for the most oxygen-limited regime with high carbon (4-AXHC), the expected percentage jumps to over 20% (20-50% across the reactors and genes; Supplemental Fig. 8B), which is substantially larger than the seqFISH estimates of about 9% for the anoxic batch culture (“NO_3_^-^ only”). Thus, under anoxic conditions with relatively little O_2_ supply, we could either infer transcriptional heterogeneity among cells, with a subpopulation expressing *nar* genes at a higher rate, or we could assume that our single-cell analysis did not capture all *nar*-expressing cells. The latter is more likely because the corresponding chemical analysis (Fig. 1) indicated that the majority of respiration is anaerobic in the most anoxic conditions. However, the possibility of a small subpopulation contributing disproportionately to denitrification cannot be ruled out (Supplementary Figure 9).

To determine whether metabolic coexistence and inferred subpopulations manifest as morphological heterogeneity, we examined the size and shape of D2M19 cells using microscopy (with batch incubation; Fig 1) and flow cytometry (with chemostat incubation; Fig 2) across different environmental conditions. In batch incubation, cells were predominantly compact and ovoid under oxic (“O_2_”) conditions but appeared longer and more elongated under anoxic (“NO_3_^-^ only”) conditions (Supplementary Fig. 10A). We quantified morphology using circularity 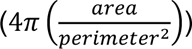 [77], where values closer to 1 indicate rounded cells and values closer to zero indicate more elongated or irregular cells. The circularity distribution shifted from unimodal in the oxic (“O_2_”) environment to bimodal under anoxic (“NO_3_^-^ only”) conditions (Supplementary Fig. 10C); with about 15-20% of the nar expressing cells exhibiting higher circularity under anoxic conditions (“NO3-”). The empirical cumulative distribution function (eCDF) of circularity values of cells expressing *nar* genes under oxic condition (“O2”) was similar to those of cells under anoxic conditions (“NO3-”), irrespective of the laters’ *nar* expression value (Supplementary Fig. 10D). The observation suggests that anoxia induces morphological changes could be driven by expression of *nar* genes (Supplementary Fig. 10C and 10D).

To assess whether these morphology-associated differences were also evident in continuously cultivated populations, we examined single-cell light-scattering properties by flow cytometry in chemostat cultures across the four oxygen and carbon regimes (Fig. 5). During the oxic stages (regime 1 and 2), D2M19 cells (n = 4 replicates) displayed a narrow distribution in both forward scatter (FSC), reflective of cell size and volume, and side scatter (SSC), indicative of and refractive index changes, suggesting a relatively homogeneous cell size and internal composition typical of active aerobic growth. As oxygen became limited in regime 3 (3-AXLC), the FSC-SSC distribution broadened, suggesting increasing morphological heterogeneity within the population. This heterogeneity may reflect divergent metabolic states among individual cells, perhaps with some cells maintaining aerobic respiration and others transitioning to nitrate respiration. By regime 4 (anoxic, high-carbon; 4-AXHC), this higher-SSC fraction became more clearly resolved as a distinct subpopulation, accompanied by a pronounced increase in SSC and a modest shift in FSC. This separation was particularly evident in reactor R2, where the higher-SSC peak accounted for ∼ 20% of the total cell population. In chemostat incubation, the increase in intracellular complexity in the high carbon denitrification conditions could be attributed to increased production of storage compounds, consistent with the NH_4_^+^ limitation (and likely nitrate assimilation) in the high carbon regime 4. Although not directly tested here with strain D2M19, *Marinobacter* species are known to produce wax esters and PHA under N limitation [78]; and the representative genes in D2M19 had higher abundance in regime 4 (Supplementary Fig. 11). This could also potentially contribute to the observed increase in SSC.

**Figure 5:**
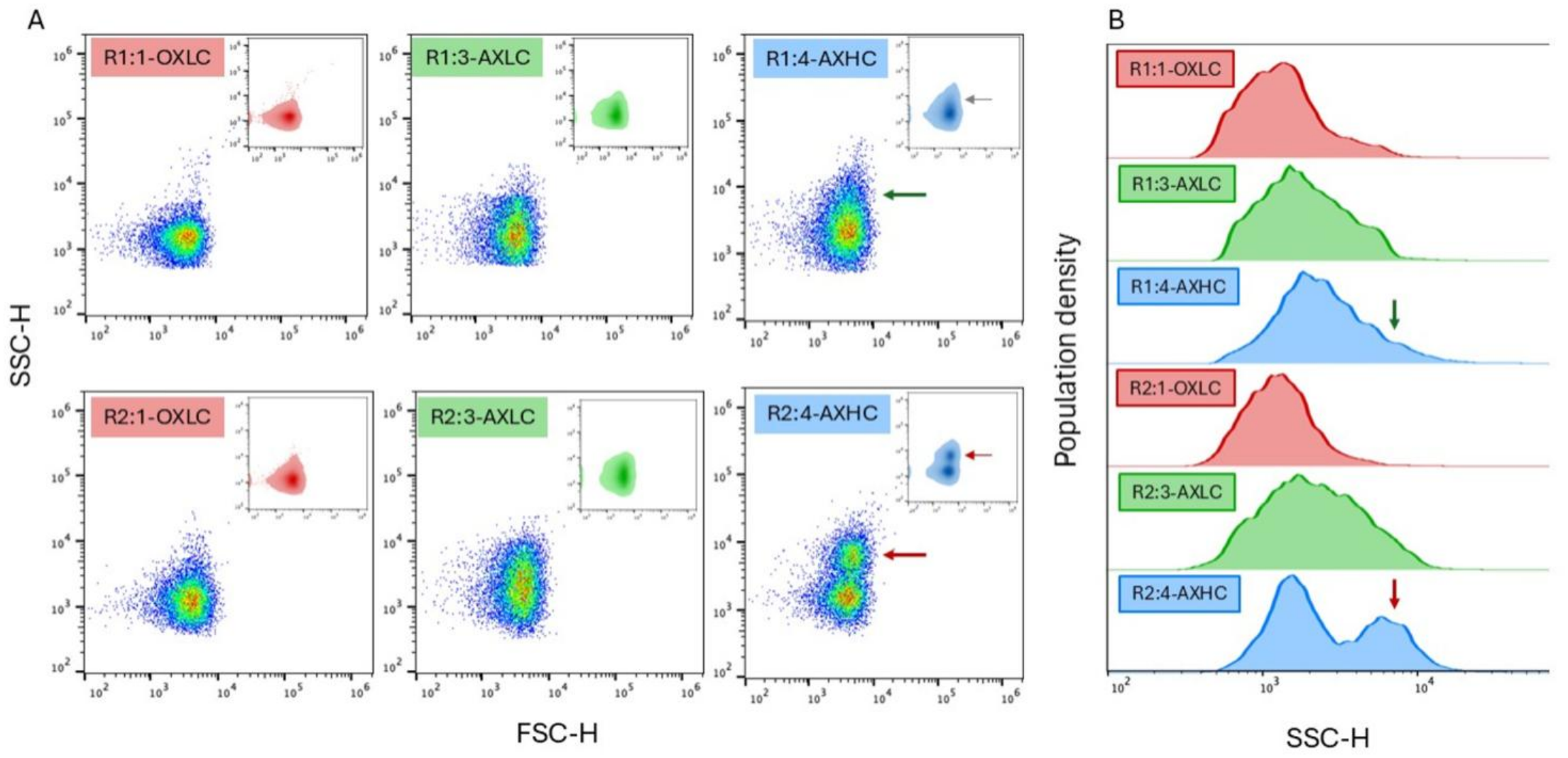
Temporal evolution of single-cell morphology analyzed by flow cytometry. (A) Dot plots and corresponding density plots (top right) show the relationship between side scatter (SSC-H, Y-axis) and forward scatter (FSC-H, X-axis), parameters indicative of cell size for *Marinobacter* sp. D2M19 across the bioreactor replicates (R1 and R2). Initially, a homogeneous population is observed. Over time, as aerobic respiration decreases and nitrate respiration becomes dominant (3-AXLC), the population diversifies, reflecting physiological adaptations to shifting environmental conditions. By regime 4 (4-AXHC), R1 and R2 has a distinct subpopulation with larger cell volumes emerges. (B) Histograms further illustrate this trend, showing a progressive increase in volumetric cell size over time, coinciding with the transition from oxic low carbon to anoxic high carbon.

Although the flow cytometric parameters do not directly measure respiratory activity, the evidence of the emergence of distinct subpopulations (Fig 5) is consistent with the seqFISH results from batch incubations (Supplementary Fig 10C) showing heterogeneity in gene expression. From this, we cannot rule out one possible interpretation that bulk aerobic-anaerobic metabolic coexistence in D2M19 in anoxic conditions may be carried out by two subpopulations: an aerobically operating subpopulation versus an anaerobically operating subpopulation, both originating from a nominally homogeneous culture. Though this association of metabolism and cell size requires testing, the inferred small size of aerobically adapted cells is consistent with the theory that small cell size increases the relative availability of oxygen to the cell via diffusive transport [24].

These preliminary single-cell observations complement the population-level transcriptomic results. Bulk measurements indicate concurrent signatures of aerobic and anaerobic respiratory pathways across oxic and anoxic regimes, whereas single-cell analyses raise the possibility that nitrate reduction gene expression may be concentrated within a subset of cells in anoxic conditions when O_2_ supply is minimal. The independent identification of a bimodal distribution of cell traits through flow cytometry provides supporting evidence of this possibility.

### Synthesis and Outlook

We used complementary geochemical, molecular, and modeling approaches to investigate the partitioning of aerobic and anaerobic respiration in the facultative marine denitrifier *Marinobacter salexigens* str. D2M19. Guided by the resource ratio theoretical framework [26], which predicts the coexistence of aerobic and denitrifying metabolisms when organic carbon availability is high relative to oxygen supply, we designed chemostat experiments and batch incubations to examine how strain D2M19 responds physiologically and transcriptionally to changes in carbon and oxygen availability. By integrating measurements of respiratory activity, gene expression, and model predictions across oxic and anoxic conditions, we sought to determine how the balance between aerobic and nitrate-based respiration shifts with resource availability.

Our results indicate that, to first order, the population adjusts its use of oxygen and nitrate in accordance with the ratio of oxygen to electron donor supply, while also sustaining aerobic and anaerobic metabolism simultaneously across oxic and anoxic conditions. Chemical data, transcriptomics, and single cell seqFISH each provided independent evidence for this overall pattern. At low oxygen supply, oxygen was consumed while nitrate was respired, demonstrating active aerobic metabolism in anoxic conditions (i.e., “cryptic oxygen cycling”) as predicted by resource ratio theory [22,26]. In departure from the theory, results also showed low levels of nitrate respiration in oxic conditions.

The observed low rates of anaerobic respiration at high oxygen levels by *Marinobacter* extend earlier studies which demonstrated the ability to carry out denitrification in oxic conditions, termed “aerobic denitrification” [29, 79, 80]. Distinct from reports of other aerobic denitrifying Marinobacter strains [29, 79, 80] however, Marinobacter strain D2M19 lacks a periplasmic *napABC* previously shown to be linked to this process, suggesting a different mechanism in our strain. Aerobic denitrification has been reported across diverse microbial taxa and environments [81–84], with much of this work focused on nitrogen removal in wastewater under oxic conditions [85, 86]. These studies indicate that oxygen availability does not necessarily impose a strict boundary between aerobic and anaerobic respiration [19], especially with a co-evolved hybrid respiratory electron transport chain [87].

The low rates of anaerobic respiration at high oxygen levels may also indicate that oxygen was not uniformly available to all cells. It is possible that microheterogeneity in time or in space within the bioreactor resulted in pockets of localized anoxia despite bulk oxygenated conditions. This interpretation is consistent with the aggregation behavior of D2M19 observed under regime 1 (oxic, low carbon; Supplementary Fig. 6), where diffusion limitation and respiratory oxygen consumption can produce anoxic cores. Future experimental set-ups could 1) quantify aggregate size distributions and incorporate aggregation formation in the modelling; or 2) deploy multiple oxygen probes at different reactor locations, complemented by microsensor measurements within aggregates, to resolve oxygen gradients at both scales.

The fact that the observed aerobic-anaerobic partitioning was broadly consistent with our quantitative predictions indicates that resource ratio theory, originally developed to explain the ecological outcomes of competition for resources among distinct populations [88], can also be applied to the behavior of a single facultative population. Overall, the metabolic partitioning of DM219 followed our calculations of φ, which normalizes the supply ratio of carbon and oxygen by the ratio demanded by the population for aerobic respiration [26]. Resource ratio theory relies on quantitative differences between populations or metabolisms, and here, redox chemistry and thermodynamics provide these constraints. Specifically, the resource ratio framework for aerobic-anaerobic metabolic competition assumes more efficient growth using oxygen versus nitrate, which is calculated from simple metabolic budgets reflecting the underlying redox reactions and reinforced here using FBA for D2M19 specifically [89] (see Materials and Methods). That a facultative population is subject to this resource ratio framework showcases that the thermodynamics of oxygen vs. nitrate respiration hold predictive power for microbial metabolism, however this metabolism is distributed among cells or populations. However, the sustained anaerobic respiration in oxic conditions, a departure from the theory, provides a new direction to explore in the ecological modeling framework. Future theoretical and modeling studies can aim to incorporate the new observations here and in follow-up studies to more mechanistically represent the behavior of facultatively aerobic populations.

Our single cell results raise the possibility of metabolically specialized subpopulations, but they may alternatively be explained by stochasticity in gene expression, and so further work is needed to investigate whether the population does partition aerobic versus anaerobic respiration through subpopulations. If subpopulation is indeed present, we may then speculate that *Marinobacter* may maintain subpopulations primed for alternative respiratory strategies, some members retaining the capacity for oxygen respiration under anoxic conditions, and others expressing denitrification genes even when oxygen is available.

Subpopulations or not, results indicate that facultative *Marinobacter* maintains the ability to use both oxygen and nitrate across the redox landscape, which may indicate bet-hedging as an ecological strategy [90–93]. In fluctuating environments characteristic of the turbulent ocean, maintaining the ability to respire aerobically as well as anaerobically may reduce the risk of complete population loss following abrupt environmental transitions. Achieving such ecological resilience via phenotypic heterogeneity would minimize the energetic cost of maintaining the complete denitrification proteome under oxic conditions by retaining a subset of cells poised to rapidly initiate anaerobic respiration following oxygen depletion. Such ecological resilience may also confer biogeochemical resilience, maintaining more stable rates of aerobic and anaerobic respiration in dynamic environments.

Our results provide insight into the mechanisms underlying facultative behavior, demonstrating that aerobic and anaerobic respiration can be maintained concurrently across oxygen gradients. Our observations suggest that this metabolic coexistence is broader than predicted from simple resource ratio theory. Results contribute to the long-term goal of developing a predictive understanding of aerobic-anaerobic partitioning within microbial populations, which will ultimately allow more robust predictions of nitrogen loss in low oxygen environments. This and subsequent studies will aid in the development of dynamic, mechanistic model descriptions of facultative behavior of denitrifying populations. If such broad aerobic-anaerobic coexistence is common among marine denitrifiers, this strategy for ecological resilience may translate into biogeochemical resilience, potentially buffering OMZs to changes in oxygen or subsurface organic carbon supply in a warming ocean.

## Author Contributions

YJ and EJZ conceived and coordinated the study, compiled the manuscript, contributed to data and result interpretation, and led writing and revision of the manuscript. EJZ and BA contributed to flux balance analysis (FBA), data analysis, interpretation of results, and manuscript editing. DU carried out transcriptomic analyses, data and result interpretation, and manuscript editing. YG conducted sequential fluorescence in situ hybridization (seqFISH) experiments. FM performed fluorescence-activated cell sorting (FACS) experiments. MSR contributed to flux balance analysis (FBA). VO and MAM provided scientific guidance, contributed to interpretation of findings, and reviewed the manuscript. All authors contributed to manuscript review, discussed the results, and approved the final version of the manuscript.

## Acknowledgements

YJ thanks Chris Pope, Sujung Lim, Ranjani Murali, Christa Smith, William Schroer, and He “Andrew” Fu for their valuable discussions, technical assistance, scientific input, and support through the course of this study. Their contributions and feedback helped strengthen the experimental and analytical rigor of the study. Funding for this project was provided by the Simons Foundation Collaboration on Principles of Microbial Ecosystems under award number SFI-LS-PRIME-00011855.

## Supplementary Figures

**Supplementary Figure 1:**
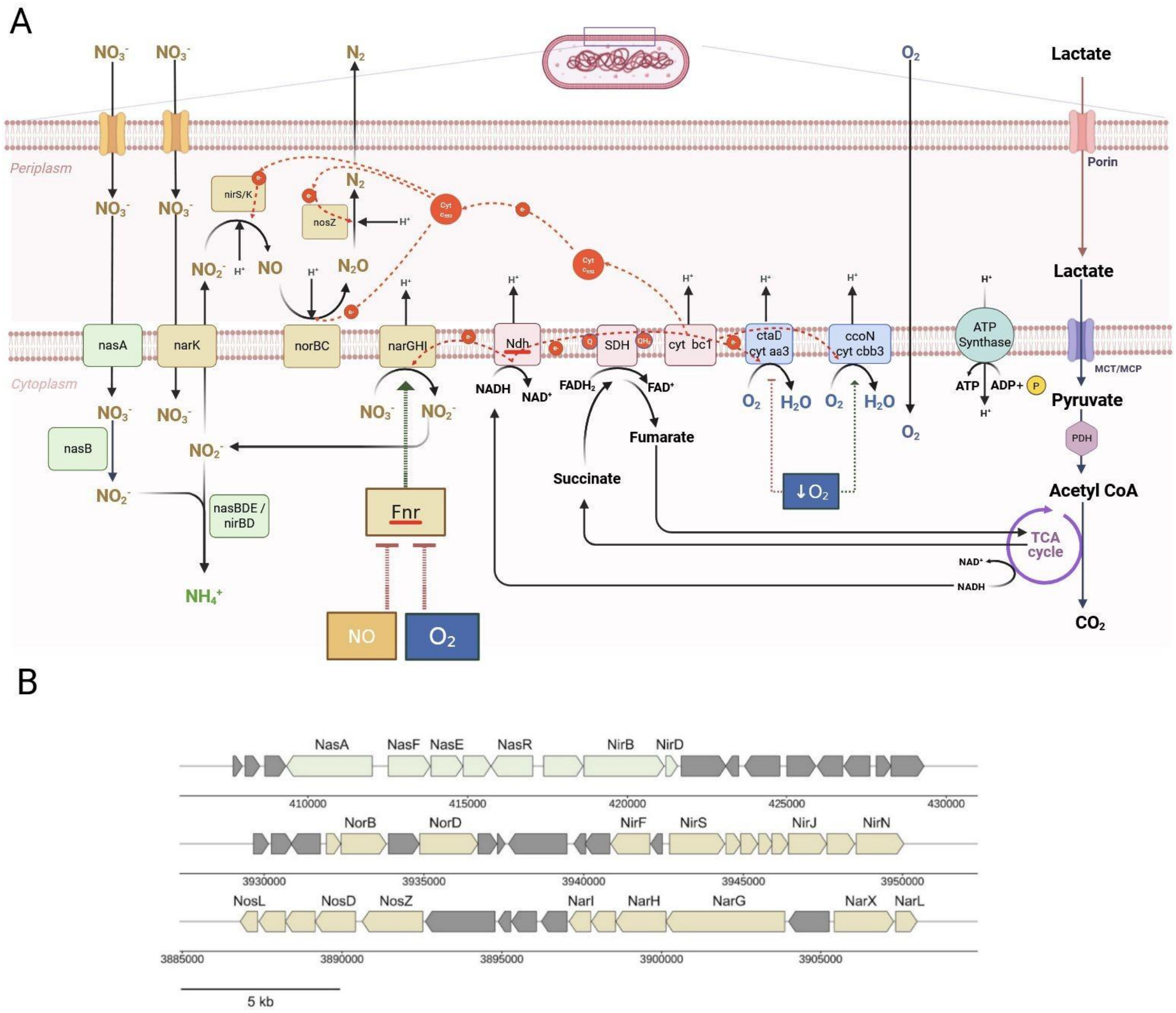
Schematic representation of central carbon metabolism and respiratory pathways encoded in the *Marinobacter* sp. D2M19 genome, highlighting the tricarboxylic acid (TCA) cycle, aerobic respiration, and denitrification. (A) Predicted membrane-associated complexes and key reductases (*narGHIJ*, *nirK/S*, *norBC*, *nosZ*) illustrate the organism’s capacity to switch between oxygen and nitrate as terminal electron acceptors. Nitrate assimilation through *NasBDE* and downstream ammonium production is also shown. (B) Denitrification and DNRA gene synteny in the *Marinobacter* sp. D2M19 genome.

**Supplementary Figure 2:**
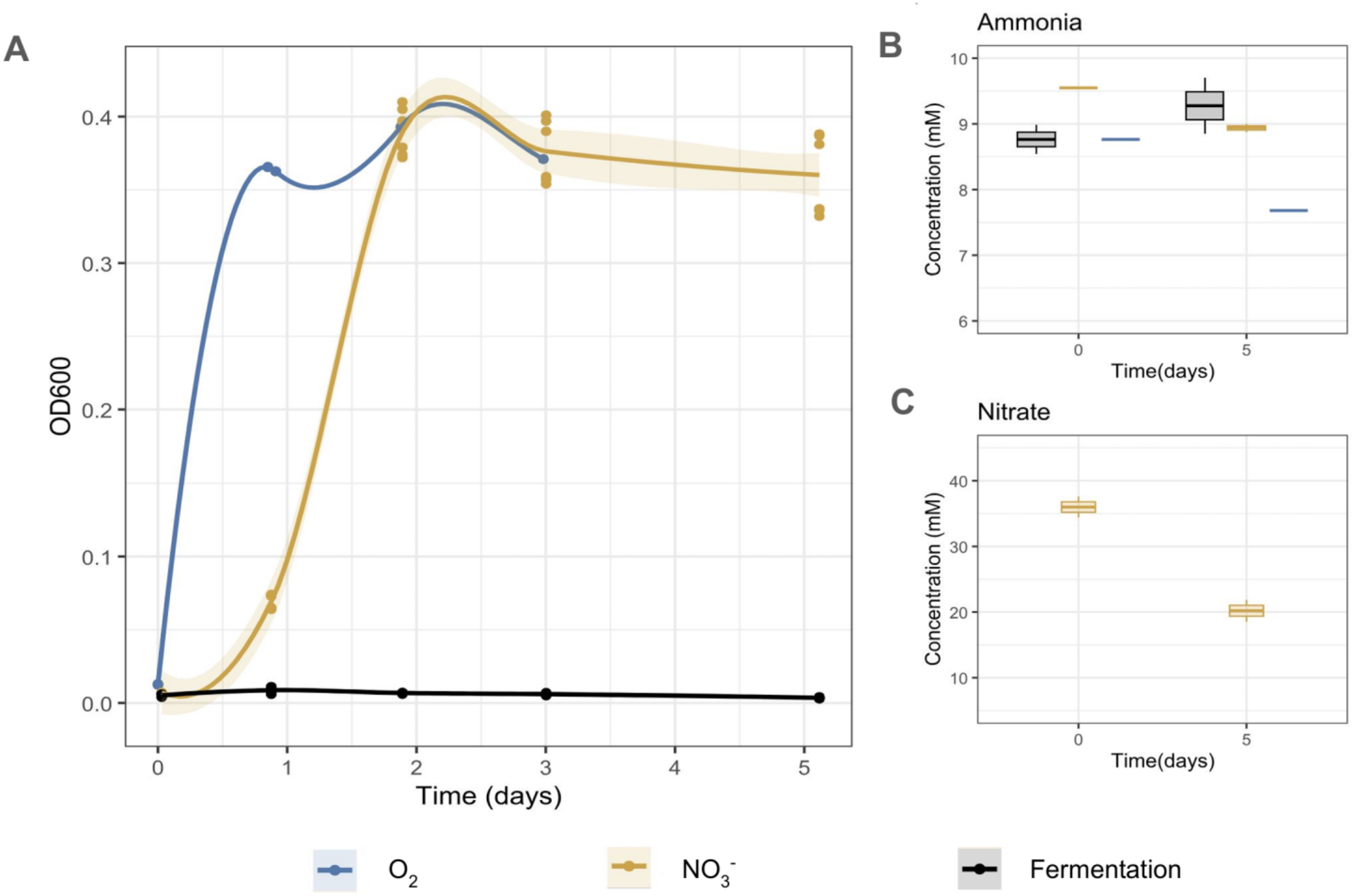
Growth response of *Marinobacter* strain D2M19 under varying redox conditions. Cultures were provided with 10 mM lactate as the carbon source and electron donor, along with either oxygen (blue), 40 mM nitrate (yellow), or under fermentative growth with no external electron acceptor (black). The strain exhibited clear growth under both oxic and nitrate-reducing (anoxic) conditions, confirming its facultative metabolic capability. In contrast, no growth occurred in the absence of an electron acceptor, indicating that str. D2M19 is incapable of fermentation with lactate as the carbon source.

**Supplementary Figure 3:**
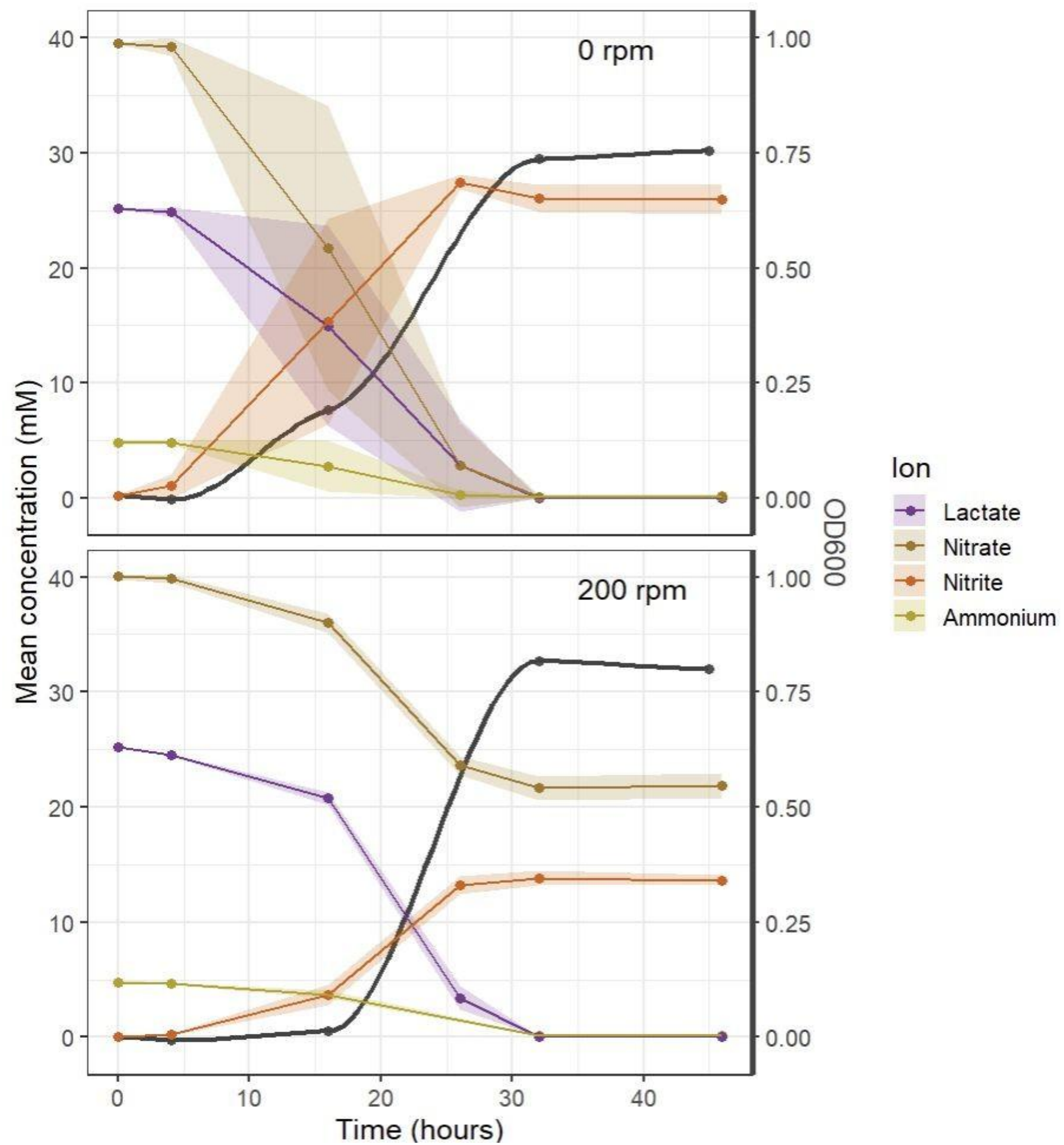
Batch incubations (100 mL of defined medium in 250 mL flasks) were conducted at different agitation rates: 0 rpm (top) and 200 rpm (bottom) to modulate oxygen availability. Nitrate reduction and nitrite accumulation were enhanced under low-agitation (oxygen-limited) conditions and suppressed under high-agitation (oxygen-rich) conditions.

**Supplementary Figure 4:**
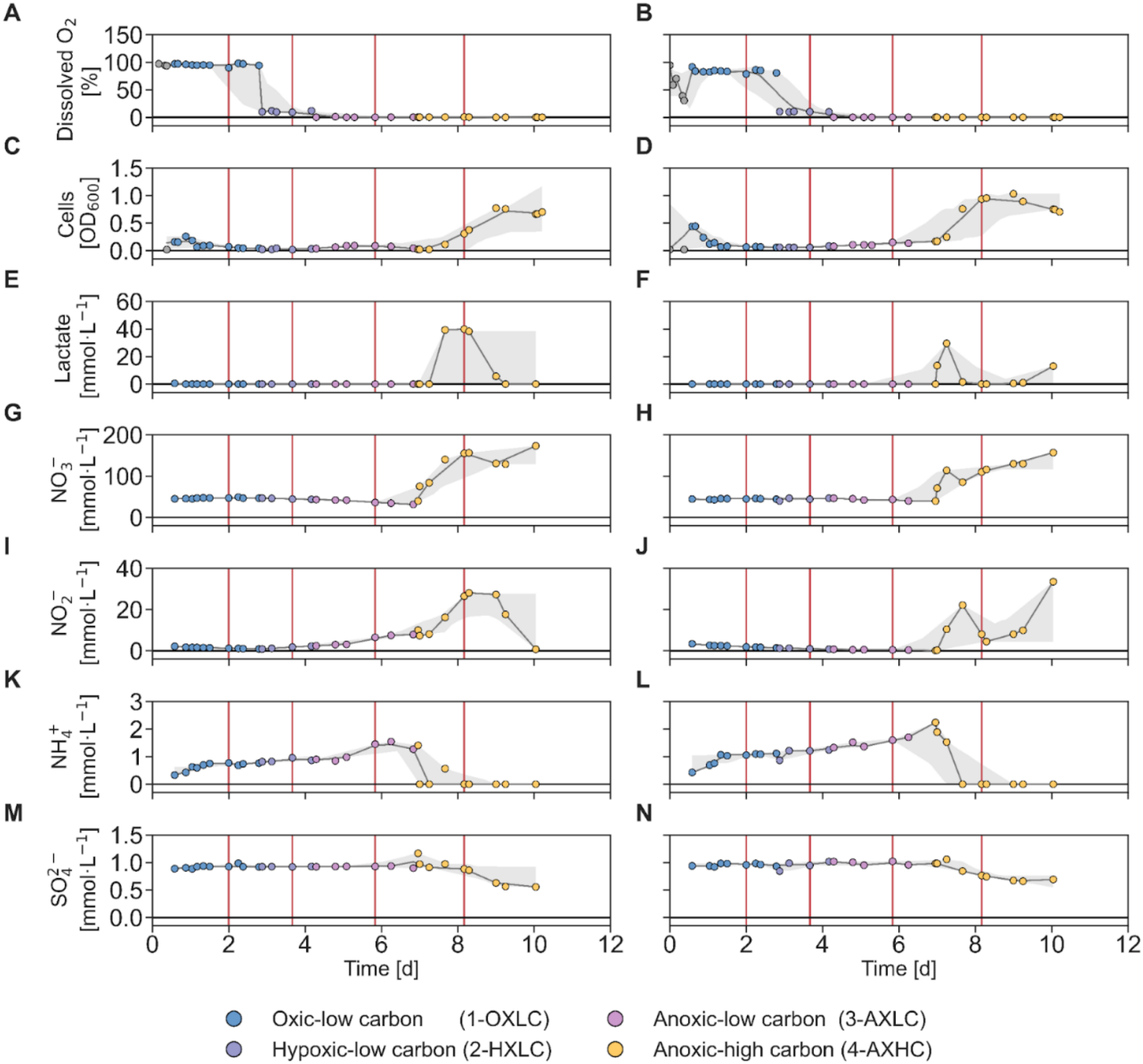
Temporal profiles of dissolved oxygen (DO), optical density (OD_600_), lactate, nitrate, nitrite, ammonium, and sulfate concentrations are shown for two replicate long term continuous culture (left and right). A steady state was established after approximately two days under controlled flow and oxygen conditions. Subsequently, oxygen levels were progressively reduced. Carbon and nitrate input increased 10-fold on day 7 to examine the coexistence of aerobic and anaerobic metabolic states under a high carbon-to-oxygen ratio. Colored points represent distinct putative respiratory regimes: aerobic nitrate respiration (pink), aerobic respiration (blue), and anoxic nitrate respiration (yellow). The red dashed vertical line indicates the time point selected for transcriptomic (population-level) analysis and FACS (single-cell) analysis. Data points represent mean values from technical replicate (3X) samples.

**Supplementary Figure 5:**
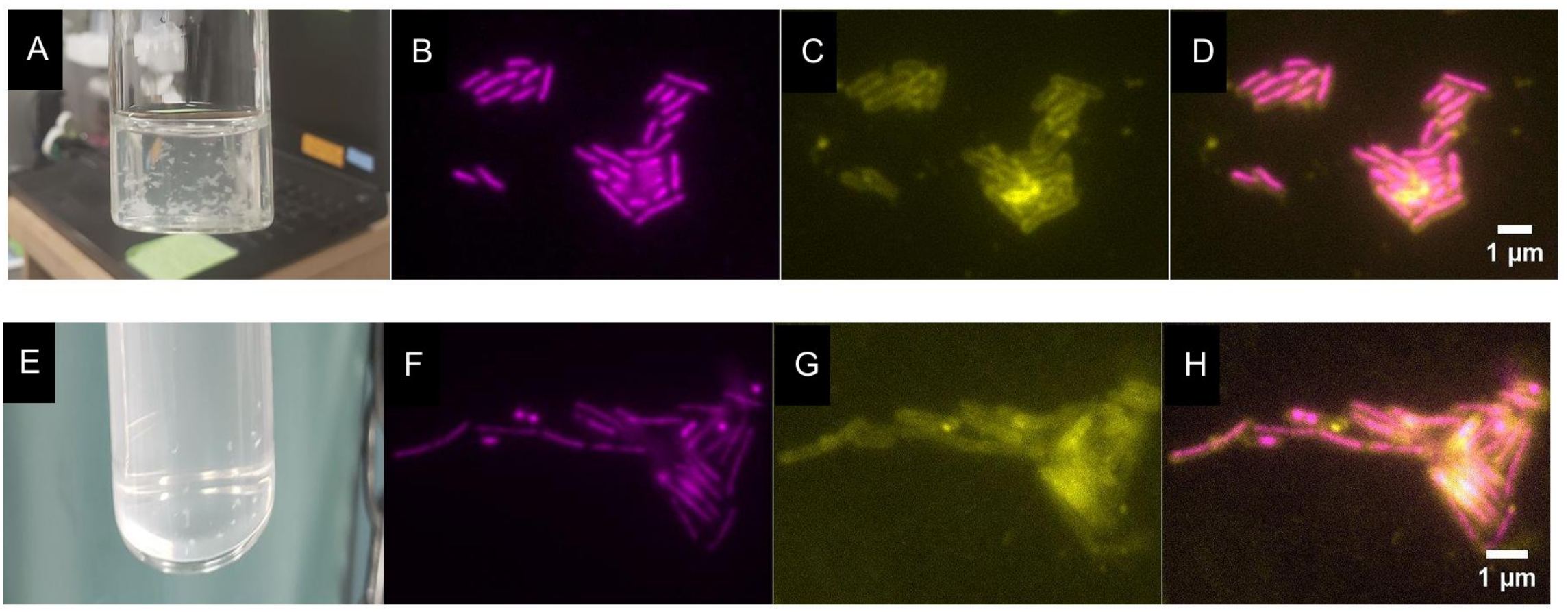
Representative images illustrating aggregation and extracellular polysaccharide production by *Marinobacter* sp. D2M19 across early and late regimes. (A–D) Regime 1 (1-OXLC) and Regime 4 (4-AXHC): (A) Photograph showing visible flocculant formation and macroscopic aggregation in culture. (B) Fluorescence microscopy image of DAPI-stained cells (magenta). (C) Wheat germ agglutinin (WGA) staining (yellow) showing capsular and extracellular polysaccharides (EPS). (D) Merged overlay demonstrating extensive EPS surrounding cell clusters and localized cellular autoaggregation. (E–H) Regime 4 (4_AXHC): (E) Photograph showing reduced visible flocculant formation relative to regime 1. (F) DAPI-stained cells (magenta). (G) WGA staining (yellow) indicates continued presence of capsular/extracellular polysaccharides. (H) Merged overlay showing persistent EPS association with cells despite reduced macroscopic aggregation. Collectively, these observations indicate that visible floc formation was more pronounced during early regimes, whereas WGA labeling remained detectable across regimes. Scale bar = 1 µm.

**Supplementary Figure 6:**
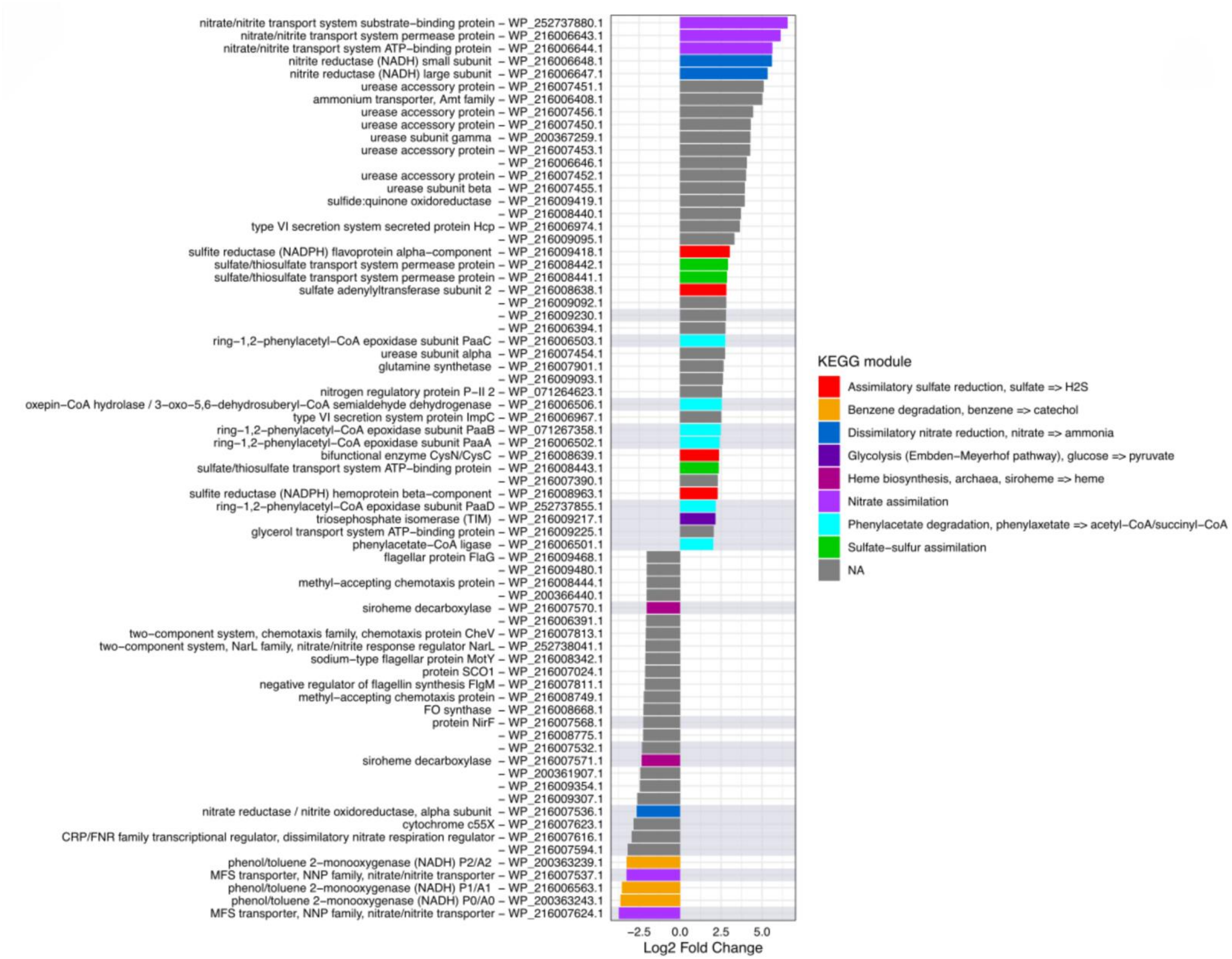
Log_2_ fold change values represent transcript abundance shifts between oxic low carbon (1-OXLC) versus anoxic high carbon (4-AXHC) phases in continuous culture. Each bar corresponds to a gene annotated by KEGG module, grouped by key metabolic pathways involved in nitrogen, sulfur, and aromatic compound transformations. Strong upregulation was observed in genes linked to dissimilatory nitrate reduction (blue), assimilatory nitrate reduction (violet), and assimilatory sulfate reduction (red). Grey bars represent genes without an associated KEGG module or genes lacking annotation.

**Supplementary Figure 7:**
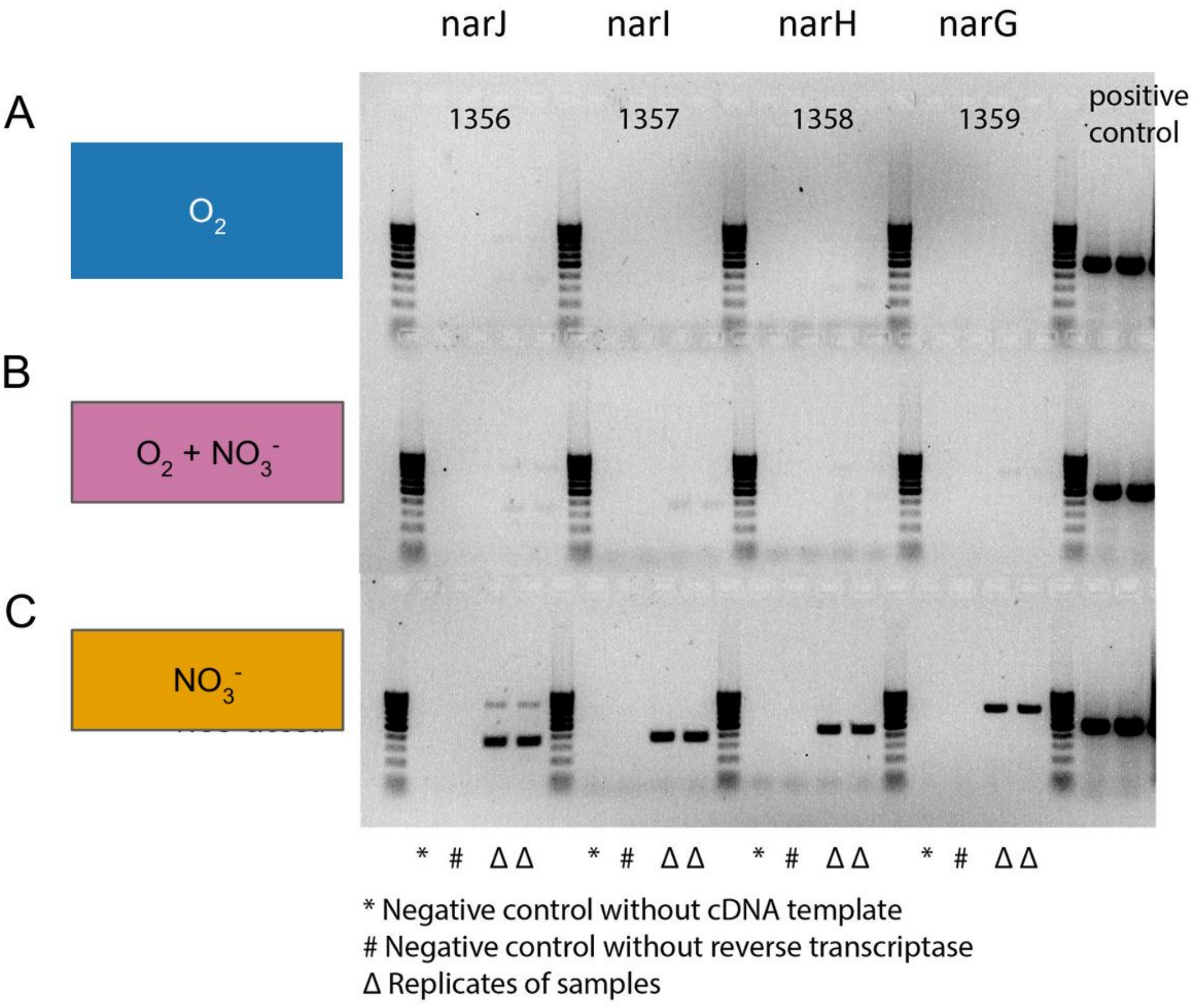
Transcriptional expression of *nar* operon genes (*narJ*, *narI*, *narH*, and *narG*) under three environmental conditions: (A) oxic (“O_2_”), (B) oxic with nitrate supplementation (“NO_3_^-^ + O_2_”), and (C) anoxic (“NO_3_^-^”). Positive mRNA expression was detected for all genes under nitrate-reducing conditions. Negative controls were carried out without cDNA template (*) and without reverse transcriptase (#).The biological replicated are shown as Δ.

**Supplementary Figure 8:**
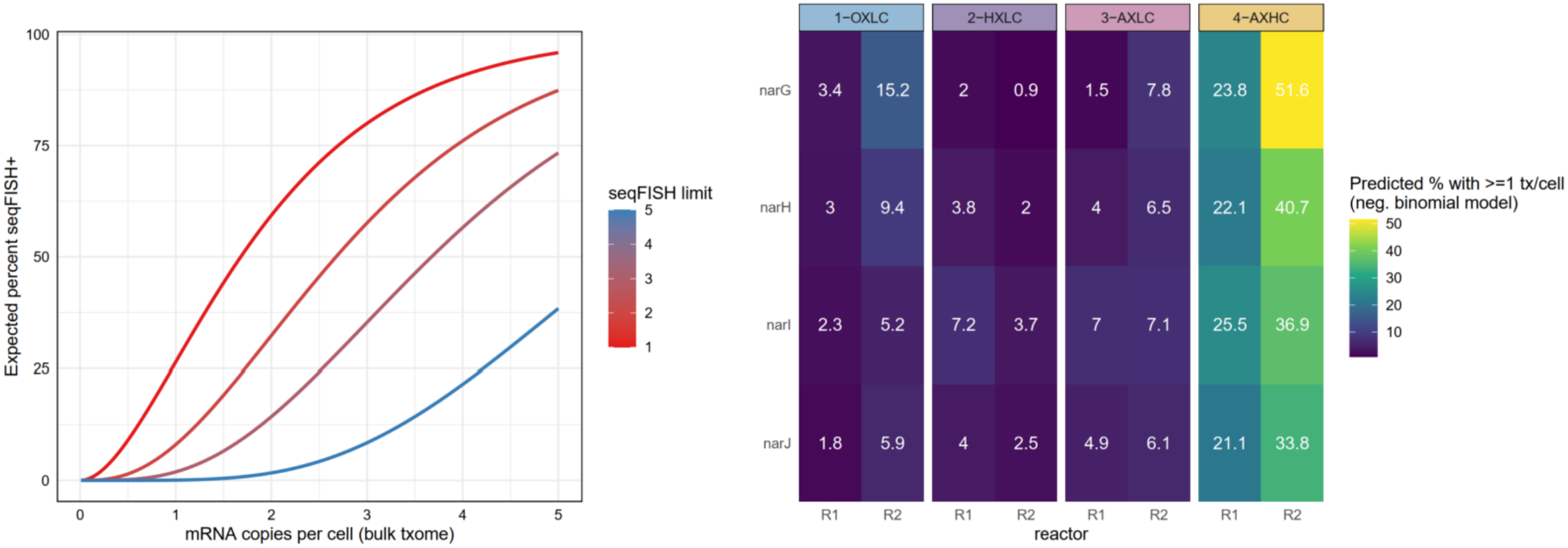
A negative binomial distribution approximation of the number of cells with at least k mRNA molecules, given a per-cell fraction of q. Left panel shows different expected percentages of cells across a range of per-cell mRNA copy numbers, with each line representing a different k (i.e. number of mRNA molecules that is the detection limit of an assay like seqFISH). Right panel shows the predicted percentage of cells with at least 1 mRNA molecule for *narGHIJ* in each timepoint, based on the empirically determined per-cell transcript counts from the bulk population transcriptome data.

**Supplementary Figure 9:**
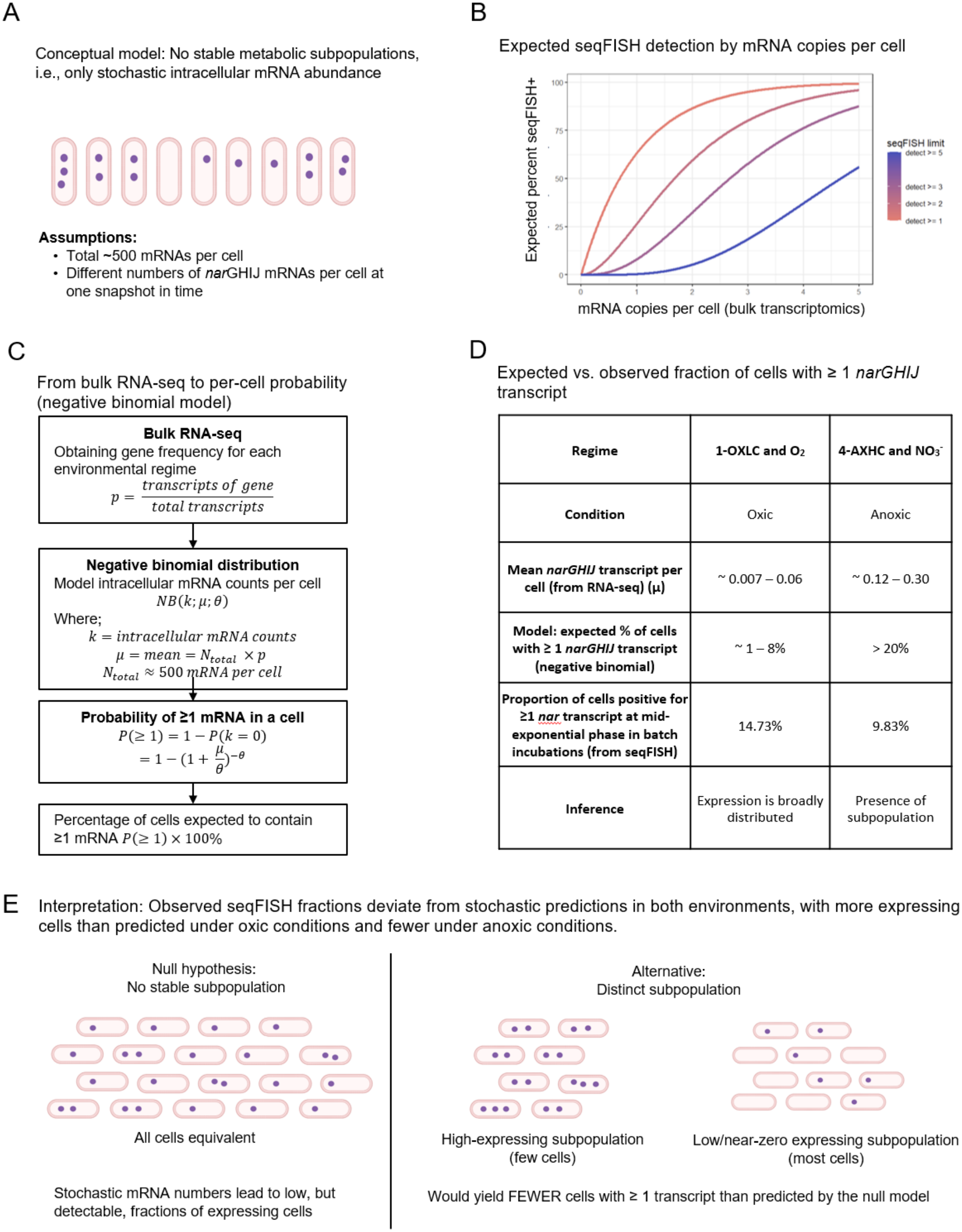
Stochastic mRNA dynamics versus metabolic subpopulation structure. (A–C) Conceptual and statistical framework for predicting the fraction of cells containing ≥1 *narGHIJ* transcript from bulk RNA-seq under a null model without stable subpopulations. (D) Comparison of model-predicted and observed fractions of *narGHIJ*-expressing cells under oxic low-carbon (1-OXLC) and anoxic high-carbon (4-AXHC) conditions. (E) Inference of the prediction model under different regimes.

**Supplementary Figure 10:**
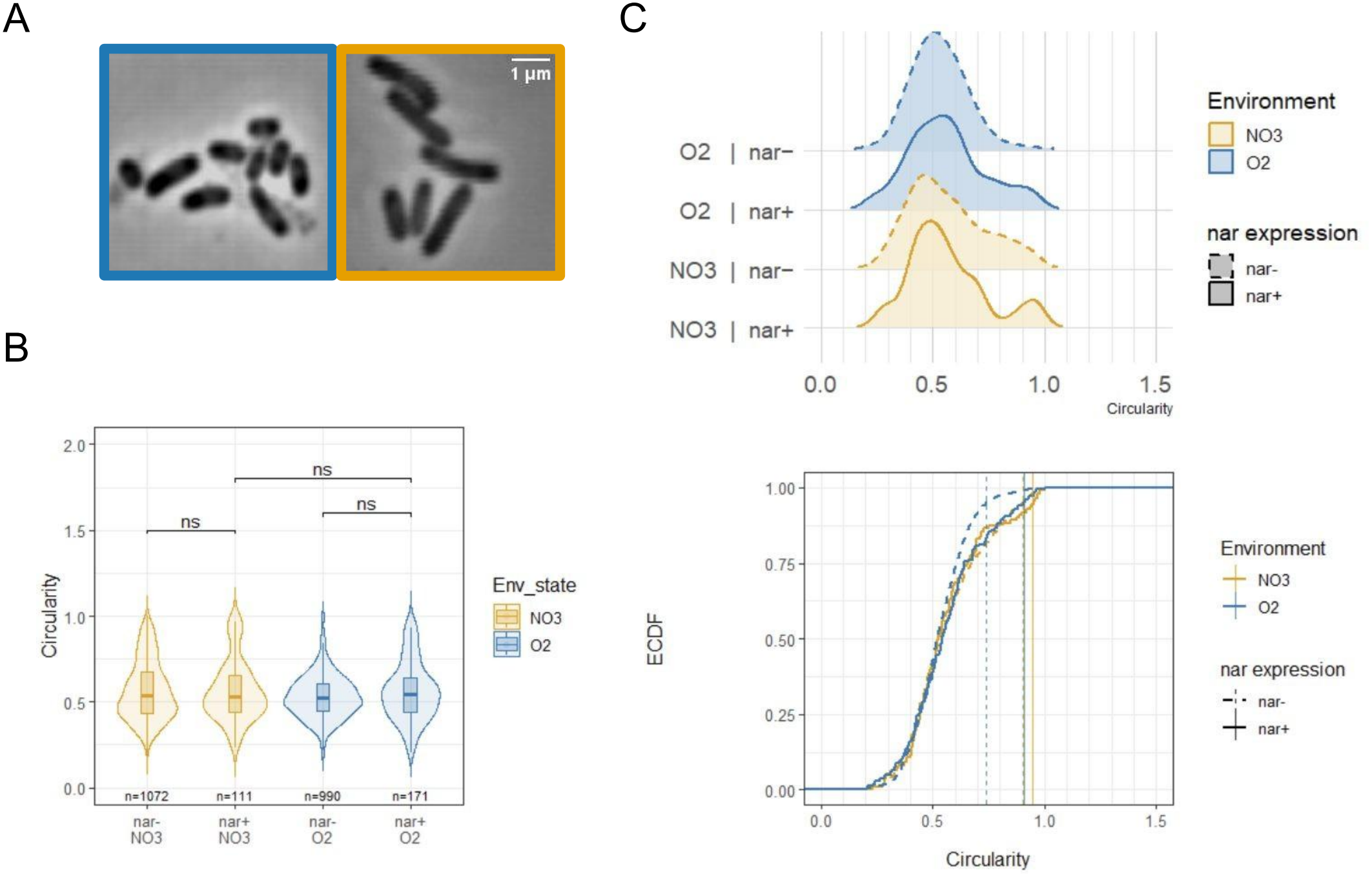
Cell circularity distributions across oxic versus anoxic environmental condition. (A) Representative phase-contrast micrographs showing cell morphology under nitrate- and oxygen-respiring conditions. Images are outlined according to environmental condition (NO_3_^-^, orange; O_2_, blue); scale bar, 1 μm. (B) Violin plots showing the distribution of cell circularity for cell expressing *nar* (labelled “*nar+”*) versus cells not expressing *nar* (labelled “*nar−”*) under under anoxic (“NO_3_^-^”) and oxic (“O_2_”) environment. Embedded box plots indicate the median and interquartile range, and sample sizes are indicated below each distribution. Statistical comparisons are shown above the groups; ns, not significant. (C) Ridgeline density plots showing the distribution of circularity for *nar−* (dashed lines) and *nar+* (solid lines) cells under each environmental condition. (D) Empirical cumulative distribution functions (ECDFs) of circularity for the four populations. Dashed and solid curves indicate *nar−* and *nar+* populations, respectively, and vertical lines indicate the 95th percentile of each distribution.

**Supplementary Figure 11:**
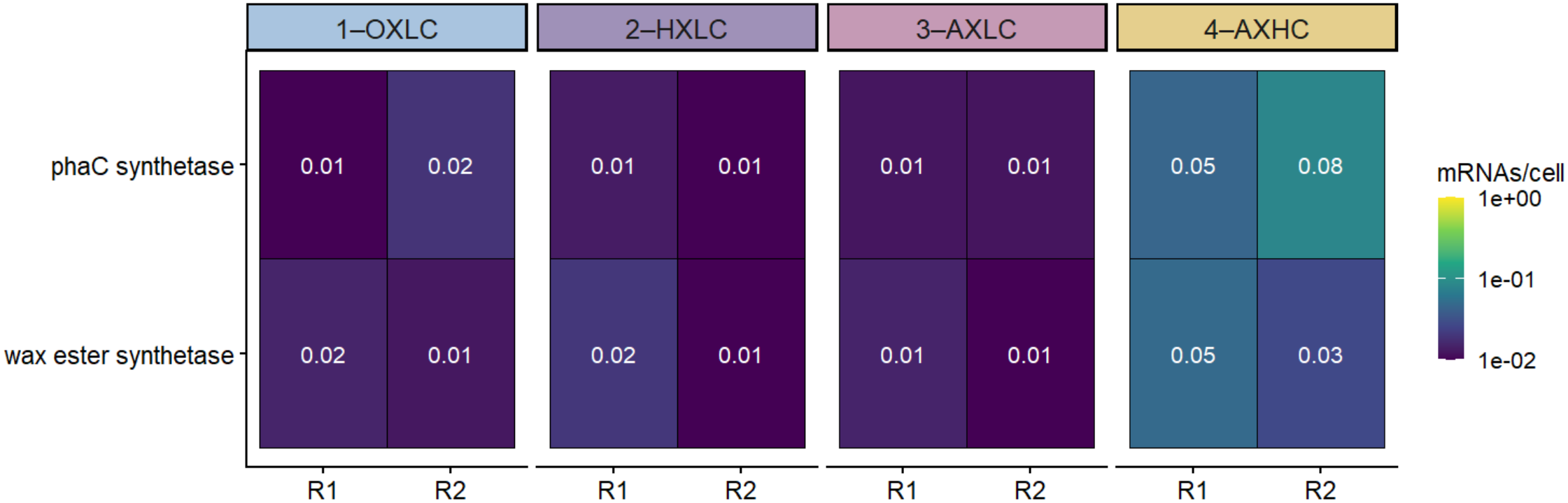
Transcript abundance of *phaC* synthetase and wax ester synthetase across the four chemostat conditions (1–OXLC, 2–MXLC, 3–AXLC, and 4–AXHC) in biological replicates R1 and R2. Values are indicated within each heatmap cell.

**Supplementary Fig 12:**
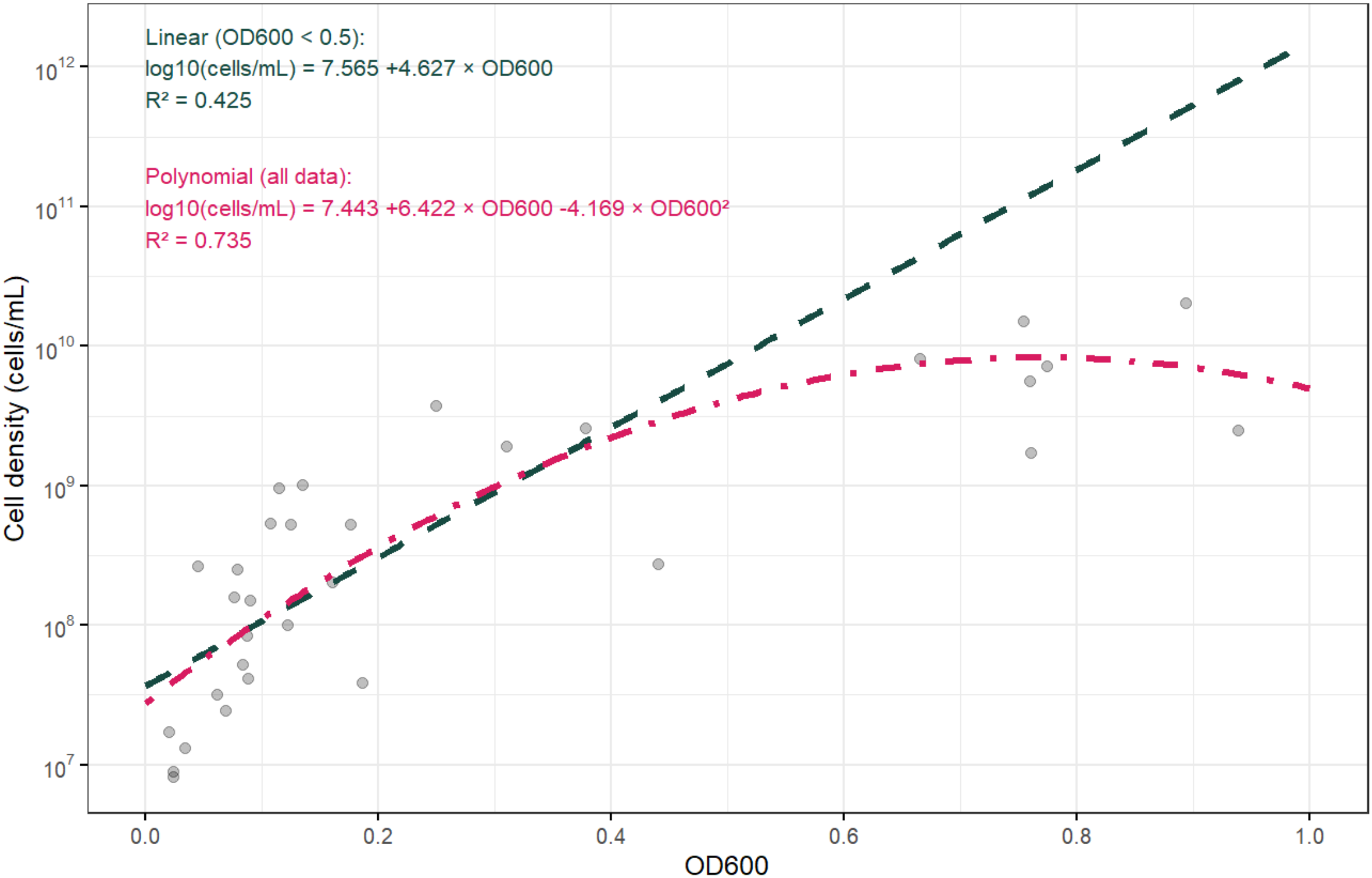
Cell densities determined by DAPI-based microscopy are plotted against corresponding OD600 measurements. The dashed line represents the linear model fitted to measurements with OD600 < 0.5 and extrapolated across the full OD600 range, while the dotted line represents a second-order polynomial fit to all measurements. Equations and R² values are shown for each model. It is likely the samples were not diluted sufficiently at higher OD_600_ values.

**Supplementary Table 1:** Single-cell expression of denitrification genes observed for batch incubation under oxic and nitrate-respiring conditions. Cells collected at the mid-exponential phase. The table shows proportion of cells positive for *narG, narH, narI,* and *narJ* transcripts, the proportion of cells positive for at least one of the *nar* gene transcript, the proportion of cells positive for more than one of the *nar* gene transcript, and the fraction of *nar* expressing genes exhibiting hybridization to multiple *nar* transcripts under each experimental condition. *n* indicates the total number of cells analyzed.

|  | *narG* | *narH* | *narI* | *narJ* | Proportion of cells positive for atleast one *nar* gene transcript (*nar*-positive percentage) | Proportion of cells positive for more than 1 *nar* gene transcript | Proportion of *nar*-positive cells with more than 1 *nar* gene transcript |
|---|---|---|---|---|---|---|---|
| O<sub>2</sub><br>(n=1161) | 3.10% | 3.88% | 9.30% | 4.48% | 14.73% | 3.79% | 25.73% |
| NO<sub>3</sub><sup>-</sup> + O<sub>2</sub><br>(n=795) | 3.78% | 2.77% | 10.47% | 6.05% | 14.75% | 5.04% | 34.19% |
| NO<sub>3</sub><sup>-</sup><br>(n=1183) | 1.69% | 4.65% | 3.72% | 3.13% | 9.38% | 3.13% | 33.33% |

